# Lower brain pH is linked to neural hyperexcitation in alcohol use disorder

**DOI:** 10.64898/2026.12.18.775028

**Authors:** Hideo Hagihara, Tomoyuki Murano, Tsuyoshi Miyakawa

## Abstract

Brain pH is routinely recorded in postmortem studies but rarely examined as a disease-relevant measure. Here, we meta-analysed pH metadata from 26 studies, finding significantly lower pH in alcohol use disorder (AUD), not readily explained by age, sex, postmortem interval, acute alcohol exposure or cirrhosis. We integrated 26 AUD brain transcriptomic datasets with a pH-associated gene reference and 76 neural hyperexcitation references. Group-level analyses linked decreased-pH-associated transcriptional patterns to metabolic, synaptic and maturational processes and hyperexcitation-related signatures. Individual-level analyses of 134 donors revealed lower pH-associated indices and higher excitation indices in AUD. Their inverse association persisted after adjustment for donor source and diagnosis. Key group- and individual-level findings were reproduced using an independently established pH-associated gene reference. Measured pH correlated positively with pH indices and negatively with excitation indices in 37 donors with matched transcriptomic data. These findings link brain pH, an underused biological measure, to neural hyperexcitation in AUD.

## Main

Alcohol consumption is deeply embedded in social and cultural life worldwide, yet alcohol-related harm remains a major global public health challenge^1–3^. According to the World Health Organization, approximately 400 million people, or 7% of the global population aged 15 years and older, live with alcohol use disorder (AUD), and alcohol consumption was attributable to 2.6 million deaths in 2019^4^. Despite this substantial burden, the neurobiological alterations associated with AUD span multiple domains, including altered energy metabolism^5^, synaptic dysfunction^6^, disrupted cellular maturation^7^, and neural hyperexcitability^8–11^. Identifying biological variables that capture shared variation across these domains may help establish an integrative framework for understanding AUD-related brain alterations.

Brain pH is one such candidate variable^12–16^. In postmortem brain studies, tissue pH is routinely reported but is usually treated as a technical covariate or tissue-quality indicator rather than as a disease-relevant biological measure^17^. Although this practice reflects legitimate concerns about agonal state, postmortem interval, medication, and other perimortem factors, converging evidence suggests that reduced brain pH, often accompanied by increased lactate levels, may reflect alterations in brain energy metabolism and neural activity^18–20^. Reduced brain pH has been reported in postmortem and magnetic resonance studies of schizophrenia, bipolar disorder, major depressive disorder, and Alzheimer’s disease^12–16^, with related pH and lactate changes also observed in controlled animal models^12,20^. Given that these disorders overlap with AUD to varying degrees in clinical features, including cognitive impairment, as well as molecular and genetic characteristics^21–24^, brain acidification may also be relevant to AUD.

A key challenge is linking measured brain pH variation to disease-associated molecular alterations. A set of pH-associated genes was identified from human postmortem cortical transcriptomic datasets^25^. We previously showed that their expression patterns can serve as surrogate indicators of brain tissue pH^26^, enabling analysis of pH-associated molecular alterations in AUD even without direct pH measurements.

Our previous studies used Running Fisher-based transcriptomic similarity indices to characterize neural hyperexcitation, cellular maturation, and altered brain pH across neuropsychiatric conditions^27–30^, primarily at the condition or group level. Although methods for scoring transcriptional signatures in individual samples are well established, the recently developed RFind-sc framework extends Running Fisher-based similarity scoring to individual cells using external reference signatures^31^. Building on this framework, individual-level analysis may reveal pH–excitation relationships beyond diagnostic group differences.

Despite growing evidence for altered brain pH across neuropsychiatric disorders, brain pH has rarely been examined as a disease-relevant measure in addiction research, and its relevance to molecular alterations in AUD remains poorly understood. Here, we performed a systematic review and meta-analysis of individual-level postmortem brain pH metadata from AUD and control cohorts, examining the potential contributions of blood alcohol concentration at death and cirrhosis. We integrated AUD brain transcriptomic datasets with pH-associated and neural hyperexcitation-related signatures at the group level, assessed diagnostic differences and associations between individual pH and neural excitation indices, and examined their relationships with measured pH in donors with matched transcriptomic data. We sought to determine whether brain pH may provide an integrative biological dimension for understanding AUD.

## Results

### Identification of postmortem brain pH datasets

Systematic screening of PubMed and GEO records identified 26 eligible study-level comparisons comprising 961 postmortem brain pH measurements (469 AUD and 492 controls), after exclusion of ineligible studies and a dataset with apparent complete donor overlap (Fig. 1; Supplementary Tables 1 and 2). Visual inspection of the funnel plot and Egger’s regression test did not indicate significant asymmetry (*t* = 0.773, *P* = 0.447), suggesting no detectable small-study effects (Supplementary Fig. 1).

**Figure 1.**
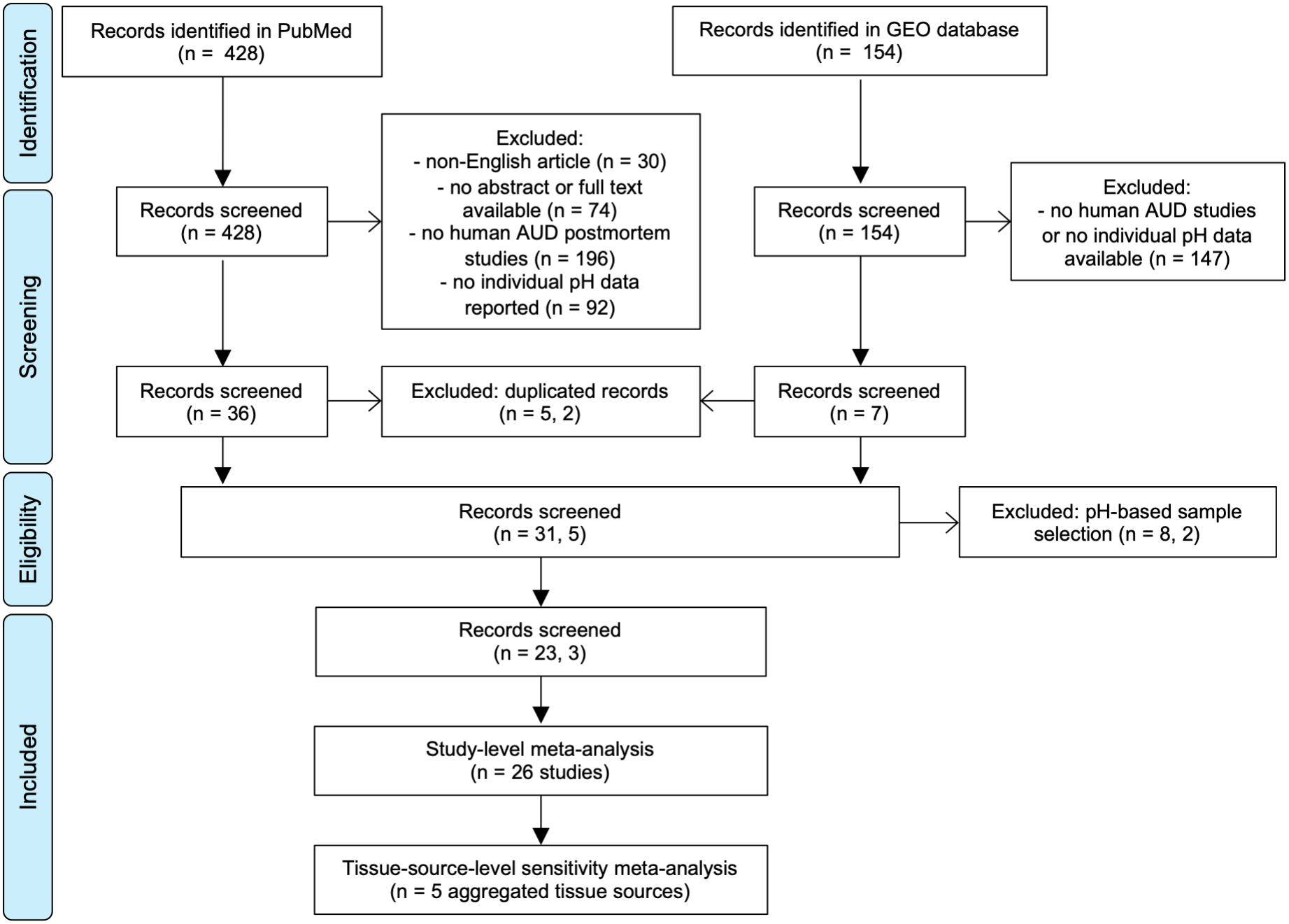
Study selection workflow for postmortem brain pH datasets. Flow diagram showing the identification, screening, eligibility assessment, and inclusion of studies reporting individual-level postmortem brain pH measurements in individuals with alcohol use disorder (AUD) and controls. Records were identified through PubMed and GEO searches, and eligible comparisons were selected after excluding ineligible records and a dataset with apparent complete donor overlap. The final study-level meta-analysis included 26 comparisons comprising 961 brain pH measurements. GEO, Gene Expression Omnibus.

### Postmortem brain pH is reduced in AUD

Among the 26 study-level comparisons, four showed significantly lower brain pH in individuals with AUD than in controls, whereas none showed a significant increase (Supplementary Table 1). Random-effects meta-analysis revealed a significant reduction in brain pH in AUD (Hedges’ *g* = −0.322, 95% CI [−0.450, −0.193], *P* = 9.56 × 10^−7^), with no significant between-study heterogeneity (*I*² = 0%, Cochran’s *Q* test, *P* = 0.583; Fig. 2).

**Figure 2.**
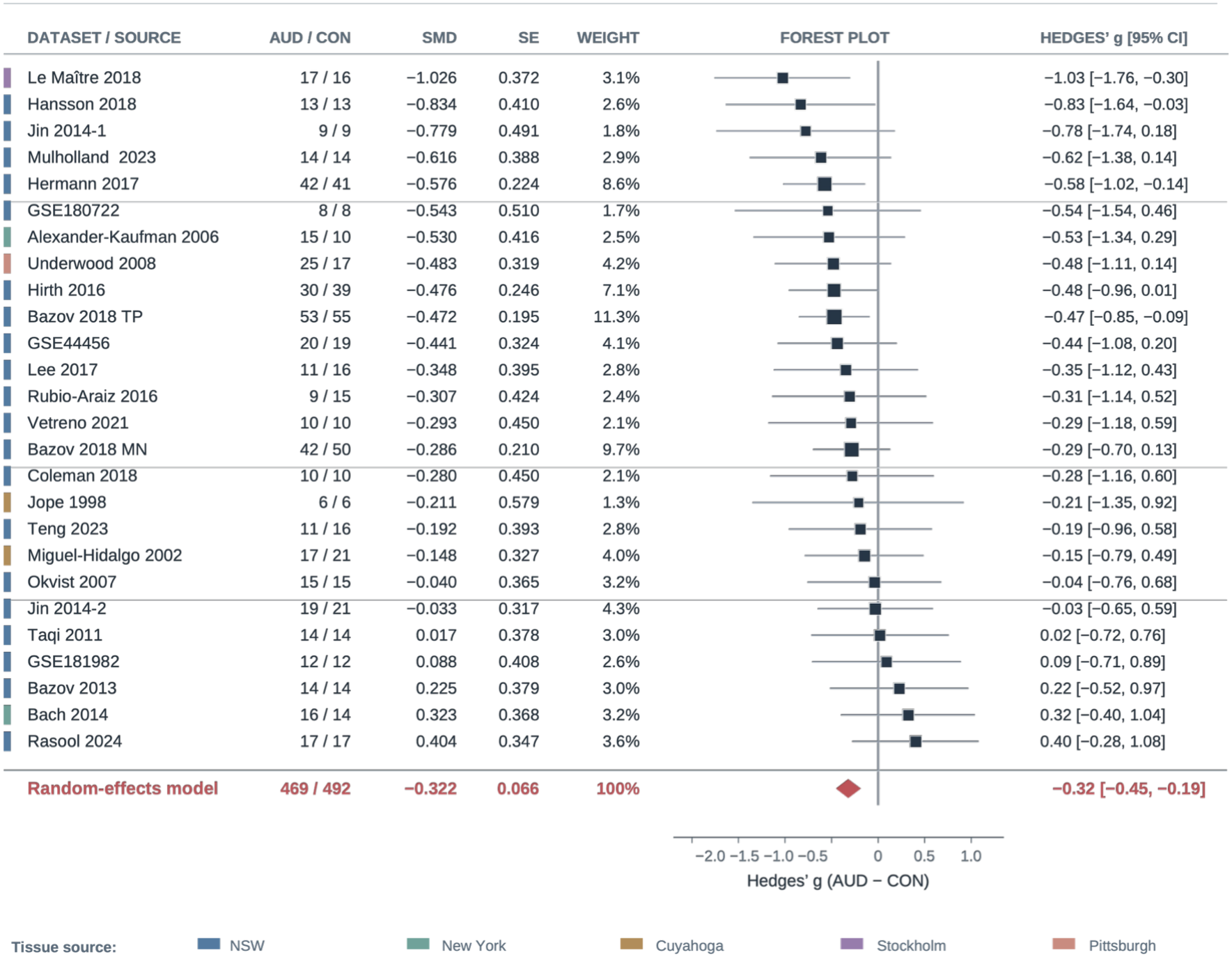
Postmortem brain pH is reduced in alcohol use disorder. Forest plot showing a random-effects meta-analysis of postmortem brain pH across 26 AUD–control comparisons (469 AUD and 492 control measurements). Effect sizes are expressed as Hedges’ *g* with 95% confidence intervals. Negative effect sizes indicate lower brain pH in AUD. The left annotation color bar indicates the tissue source for each comparison. The pooled effect was estimated using restricted maximum likelihood (REML) with Wald inference. AUD, alcohol use disorder; CI, confidence interval.

Two-way ANOVA showed a significant effect of diagnosis on brain pH (*P* = 3.03 × 10^−4^), but no significant effects of sex (*P* = 0.168) or the diagnosis-by-sex interaction (*P* = 0.887; Fig. 3a). Brain pH was modestly negatively correlated with age (*r* = −0.136, *P* = 0.00135; Fig. 3b) and positively correlated with postmortem interval (PMI; *r* = 0.142, *P* = 8.19 × 10^−4^). ANCOVA accounting for study, diagnosis, their interaction, age, and PMI confirmed a significant effect of diagnosis (*F* = 20.136, *P* = 8.23 × 10^−6^), indicating that the reduction in brain pH in AUD persisted after adjustment for these covariates.

**Figure 3.**
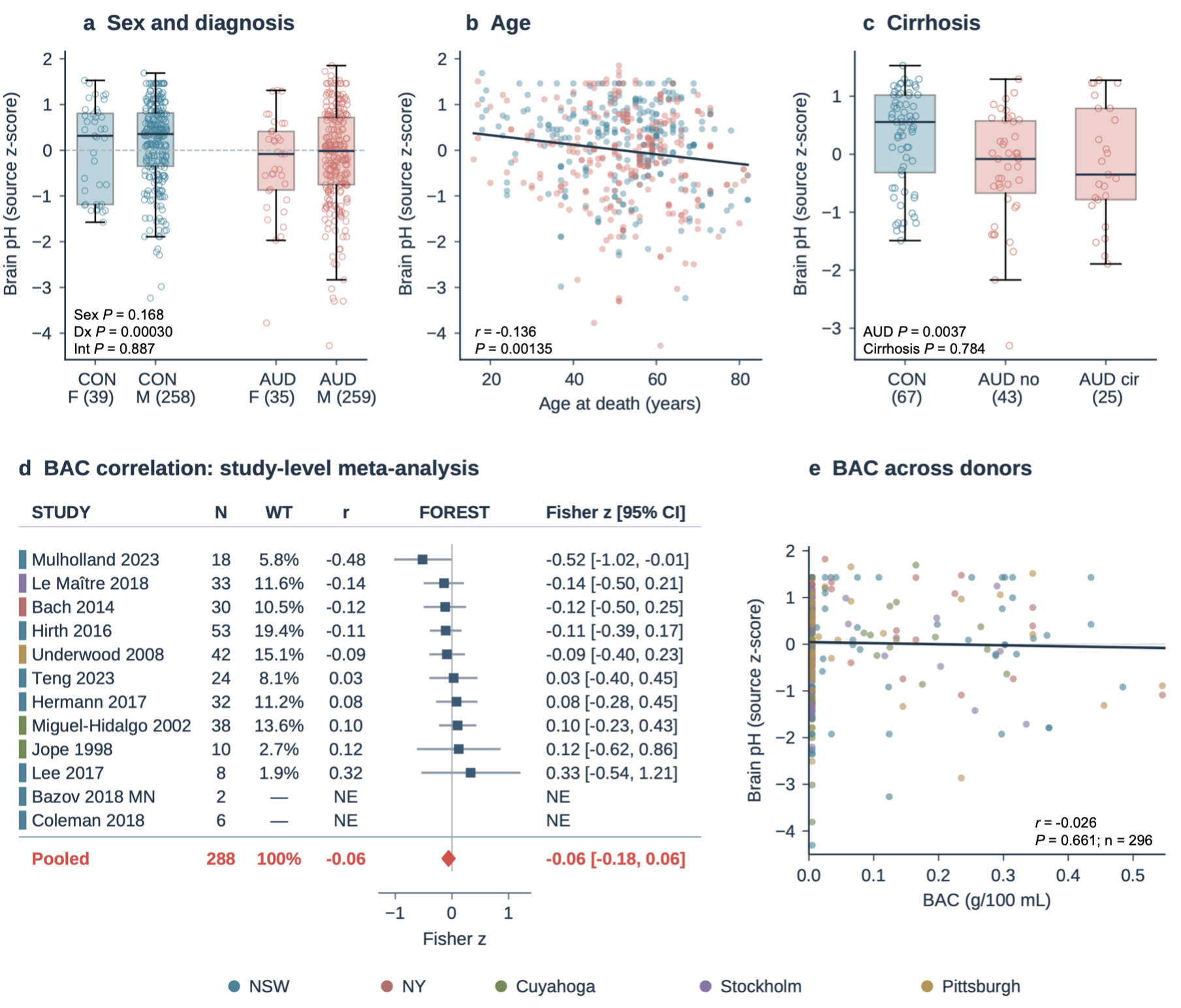
Associations of postmortem brain pH with demographic characteristics, liver cirrhosis, and blood alcohol concentration. **a,** Brain pH by diagnosis and sex, evaluated using two-way ANOVA. **b,** Association between brain pH and age at death, evaluated using Pearson correlation analysis. **c,** Brain pH in controls, AUD individuals without cirrhosis, and AUD individuals with cirrhosis. Differences were assessed using multiple linear regression with AUD diagnosis and cirrhosis status as binary explanatory variables. **d,** Random-effects meta-analysis of correlations between brain pH and blood alcohol concentration (BAC) across 10 evaluable study-level datasets, using Fisher *z*-transformed Pearson correlation coefficients. **e,** Association between brain pH and BAC across 296 individuals from five independent tissue sources, evaluated using Pearson correlation analysis. Brain pH values in a–c and e were standardized within tissue sources. Numbers in parentheses indicate sample sizes. AUD, alcohol use disorder; CON, controls; Dx, diagnosis; Int, interaction; CI, confidence interval.

To address potential donor overlap among studies derived from the same tissue source, we consolidated donor records and performed an additional meta-analysis of 591 individuals (294 AUD and 297 controls) across five independent tissue sources. The reduction in brain pH remained significant (Hedges’ *g* = −0.295, 95% CI [−0.559, −0.031], *P* = 0.036; Supplementary Fig. 2). ROC analysis using tissue-source-standardized brain pH showed modest discrimination between AUD and control individuals (LOOCV AUC = 0.575; Supplementary Fig. 3).

### Brain pH reduction in AUD is not readily explained by comorbid cirrhosis or acute alcohol exposure

Because liver cirrhosis can cause systemic metabolic disturbances^32^, we examined whether comorbid cirrhosis contributed to reduced brain pH in AUD. Data were available for 135 individuals, comprising 67 controls, 43 AUD individuals without cirrhosis, and 25 AUD individuals with cirrhosis (Fig. 3c). Multiple linear regression revealed significantly lower brain pH in AUD individuals without cirrhosis than in controls (*β* = −0.523, *P* = 0.004), with no significant additional effect of cirrhosis among AUD individuals (*β* = 0.063, *P* = 0.784). These findings suggest that reduced brain pH in AUD cannot be explained solely by comorbid cirrhosis.

We next examined whether reduced brain pH in AUD was associated with acute alcohol intoxication at death. Blood alcohol concentration (BAC) data were available from 12 study-level datasets originating from five independent tissue sources. Of these, correlations could be estimated for 10 datasets (288 individuals). Random-effects meta-analysis revealed no significant association between brain pH and BAC (pooled *r* = −0.060, *P* = 0.337; Fig. 3d). Consistent results were obtained in the meta-analysis of five independent tissue sources (pooled *r* = −0.026, *P* = 0.658; Supplementary Fig. 4) and in the pooled individual-level correlation analysis (n = 296, *r* = −0.026, *P* = 0.661; Fig. 3e). These findings provide no evidence that brain pH reduction in AUD is primarily attributable to acute alcohol exposure at death, suggesting that it may reflect more sustained neurometabolic alterations.

### pH-associated transcriptional changes implicate energy metabolism, synaptic organization, and maturational processes

Pathway-level meta-analysis integrating the directional pH-associated signature^26^ with 26 AUD brain transcriptomic comparisons (Fig. 4a) identified biological processes related to energy metabolism, synaptic signaling, and development or morphogenesis (Fig. 4b; Supplementary Table 4). Extracellular matrix-related enrichment further suggested the involvement of processes associated with synaptic plasticity^33^ and neuronal maturation^34^.

**Figure 4.**
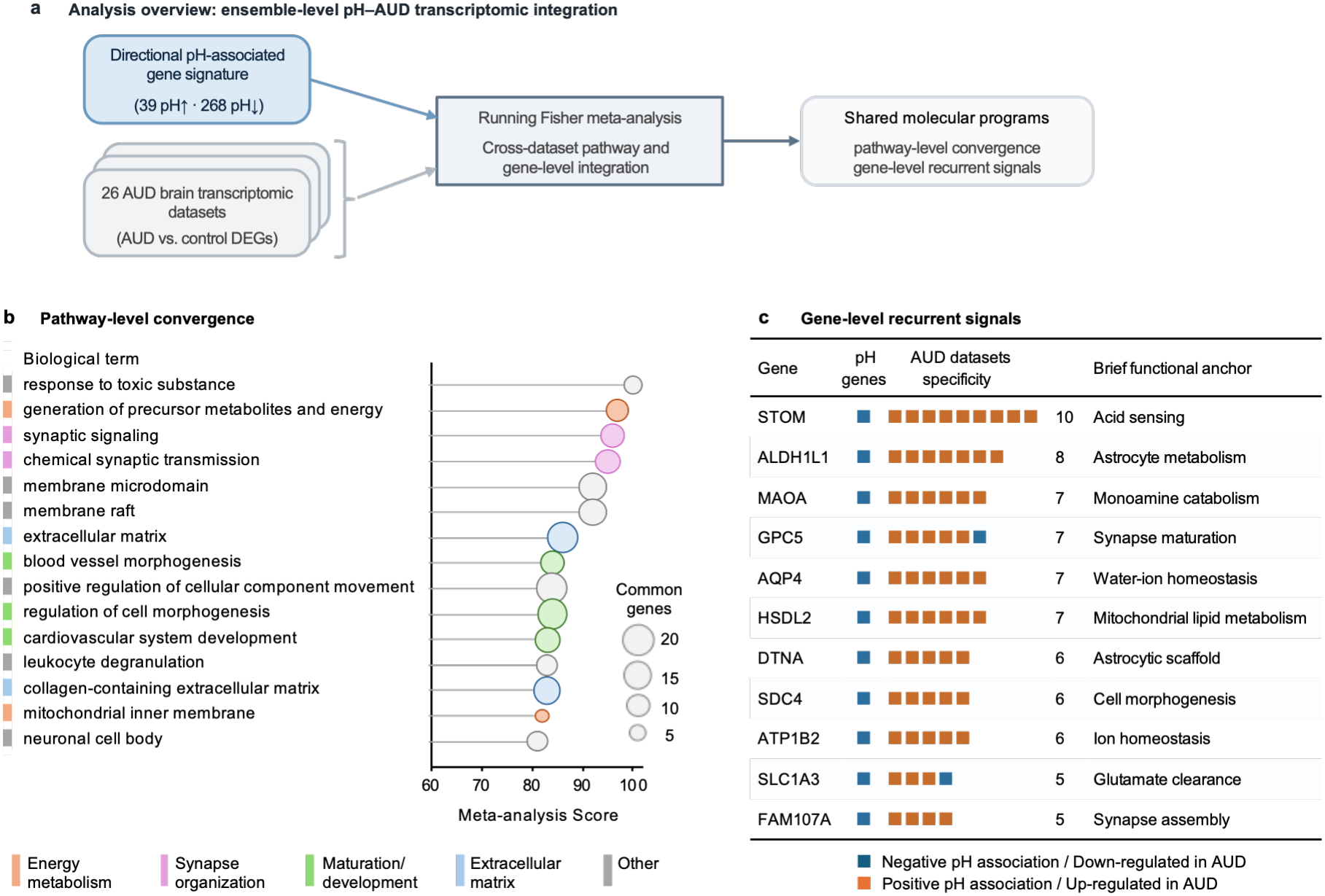
pH-associated transcriptional alterations in AUD implicate metabolic, synaptic, and maturational processes. **a,** Schematic overview of pathway- and gene-level meta-analyses integrating a directional pH-associated transcriptional signature (39 positively and 268 negatively associated genes) with 26 AUD brain transcriptomic comparisons. **b,** Representative Gene Ontology terms and pathways recurrently enriched across the input profiles, including categories related to energy metabolism, synaptic signaling, extracellular matrix organization, and cellular development or morphogenesis. **c,** Representative genes recurrently altered across AUD datasets in a direction consistent with decreased pH-associated transcriptional patterns. Specificity indicates the number of input profiles in which each gene was represented, among 27 profiles comprising 26 AUD comparisons and the pH-associated reference. AUD, alcohol use disorder.

At the gene level, several genes negatively associated with brain pH, including *STOM*, *ALDH1L1*, *MAOA*, *AQP4*, and *HSDL2*, were recurrently upregulated across AUD datasets (Fig. 4c; Table 1; Supplementary Table 5). These genes are associated with acid sensing, astrocytic metabolic functions, monoamine metabolism, water and ion homeostasis, and mitochondrial metabolism. Together, these findings suggest that decreased pH-associated transcriptional patterns in AUD involve coordinated alterations in metabolic regulation, cellular homeostasis, and synaptic or structural organization.

**Table 1.** Recurrently altered genes across AUD- and pH-associated brain transcriptomic profiles. Genes were identified by gene-level meta-analysis of 27 input profiles comprising 26 AUD–control transcriptomic comparisons and one directional pH-associated gene signature. Specificity represents the number of profiles in which a gene was identified and does not necessarily indicate concordant regulation across all profiles. The direction of association with pH and the numbers of AUD comparisons showing upregulation or downregulation are indicated in parentheses. AUD, alcohol use disorder.

| Gene | EntrezGene ID | Gene Description | Specificity (out of 27) |
|---|---|---|---|
| STOM | 2040 | stomatin | 10 (pH↓; AUD↑9↓0) |
| ALDH1L1 | 10840 | aldehyde dehydrogenase 1 family, member L1 | 8 (pH↓; AUD↑7↓0) |
| MAOA | 4128 | monoamine oxidase A | 7 (pH↓; AUD↑6↓0) |
| GPC5 | 2262 | glypican 5 | 7 (pH↓; AUD↑5↓1) |
| AQP4 | 361 | aquaporin 4 | 7 (pH↓; AUD↑6↓0) |
| HSDL2 | 84263 | hydroxysteroid dehydrogenase like 2 | 7 (pH↓; AUD↑6↓0) |
| DTNA | 1837 | dystrobrevin, alpha | 6 (pH↓; AUD↑5↓0) |
| SDC4 | 6385 | syndecan 4 | 6 (pH↓; AUD↑5↓0) |
| ATP1B2 | 482 | ATPase, Na+/K+ transporting, beta 2 polypeptide | 6 (pH↓; AUD↑5↓0) |
| SLC1A3 | 6507 | solute carrier family 1 (glial high affinity glutamate transporter), member 3 | 5 (pH↓; AUD↑3↓1) |
| FAM107A | 11170 | family with sequence similarity 107, member A | 5 (pH↓; AUD↑4↓0) |
| LPP | 4026 | LIM domain containing preferred translocation partner in lipoma | 5 (pH↓; AUD↑2↓2) |
| RHOBTB3 | 22836 | Rho-related BTB domain containing 3 | 5 (pH↓; AUD↑3↓1) |
| TNS1 | 7145 | tensin 1 | 5 (pH↓; AUD↑2↓2) |
| TMEM47 | 83604 | transmembrane protein 47 | 5 (pH↓; AUD↑4↓0) |
| LRP10 | 26020 | low density lipoprotein receptor-related protein 10 | 5 (pH↓; AUD↑4↓0) |

### Group-level associations between decreased pH-associated transcriptional patterns and neural hyperexcitation in AUD

Following exploratory analyses using the Running Fisher algorithm implemented in BaseSpace Correlation Engine^35^, we used an RFind-based variant of Running Fisher^31^ to calculate pH indices for 26 AUD brain transcriptomic comparisons, reflecting the direction and strength of similarity to the pH-associated gene signature (Fig. 5a). Sixteen comparisons showed negative pH indices, and the distribution was significantly shifted below zero (Wilcoxon signed-rank test, *P* = 0.018; Fig. 5b). Negative indices indicate similarity to transcriptional patterns associated with lower brain pH^26^, t consistent with our meta-analysis of measured pH (Fig. 2).

**Figure 5.**
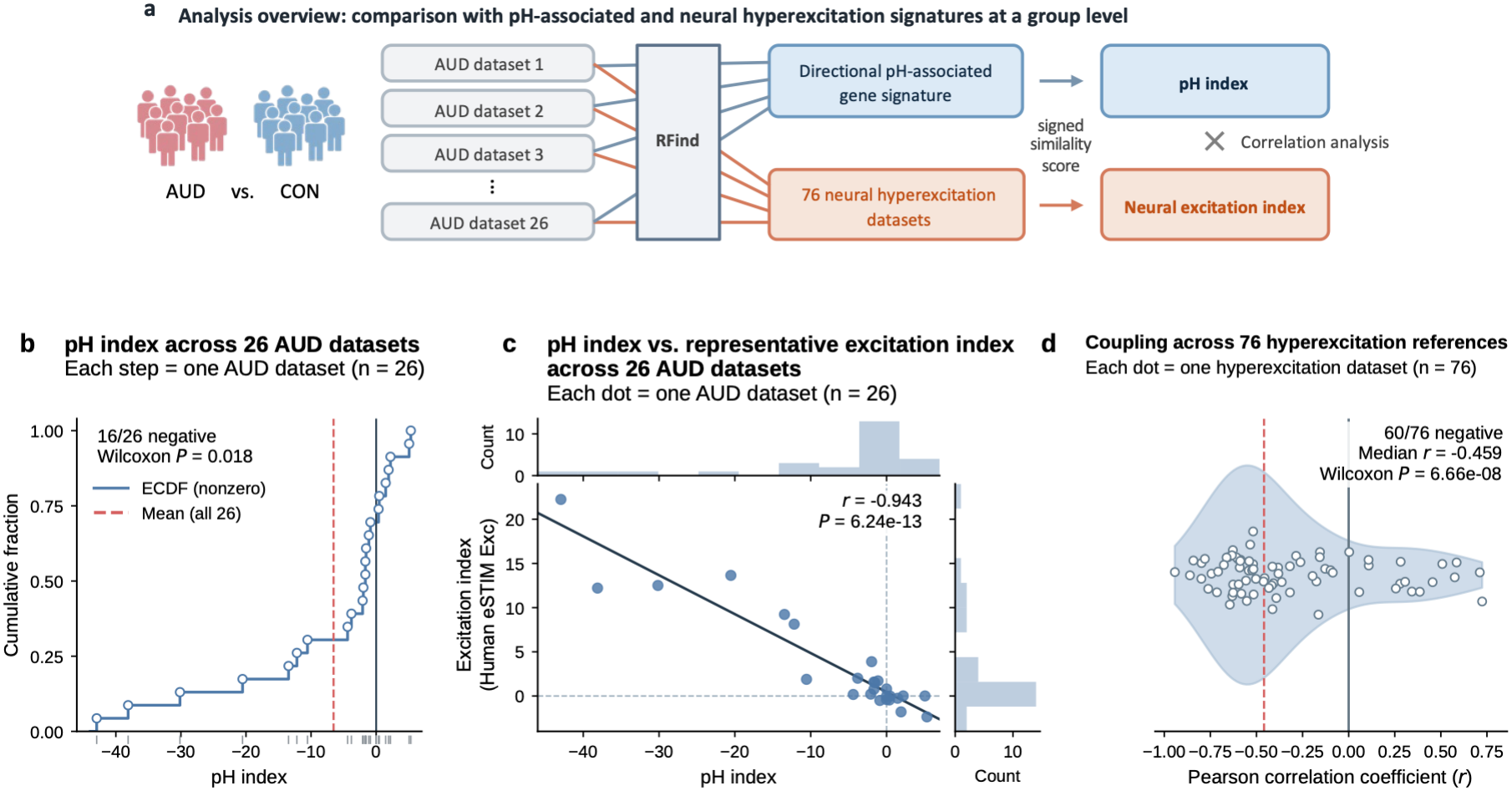
Group-level associations between decreased pH-associated transcriptional patterns and neural hyperexcitation in AUD. **a,** Schematic overview of the analytical workflow. Each of the 26 AUD brain transcriptomic comparisons was evaluated against the directional pH-associated gene signature and 76 neural hyperexcitation-related reference signatures using an RFind-based Running Fisher approach. Signed similarity scores were used as pH and neural excitation indices, respectively. **b,** Empirical cumulative distribution function (ECDF) of nonzero pH indices across AUD comparisons. Of the 26 comparisons, 16 had negative indices, seven had positive indices, and three had zero indices. The distribution was evaluated against zero using a two-sided Wilcoxon signed-rank test. **c,** Relationship between pH and neural excitation indices across the 26 AUD comparisons using EXC_75 (GSE224952; transcriptional response of human cortical excitatory neurons to acute electrical stimulation, Human eSTIM Exc) as a representative excitation reference. Each point represents one AUD comparison. The association was evaluated using Pearson correlation analysis. **d,** Distribution of Pearson correlation coefficients calculated across the 26 AUD comparisons for each of the 76 excitation references. Each point represents one reference signature. The distribution was evaluated against zero using a two-sided Wilcoxon signed-rank test. AUD, alcohol use disorder; ECDF, empirical cumulative distribution function.

To investigate the relationship with neural hyperexcitation, we compared each of the 26 AUD transcriptomic profiles with 76 neural hyperexcitation-related reference signatures spanning different species, brain regions, and experimental paradigms (Fig. 5a). For each excitation reference, we calculated the Pearson correlation between pH and neural excitation indices across the 26 AUD comparisons. Using a transcriptional signature derived from human cortical excitatory neurons following acute electrical stimulation (Human eSTIM Exc; EXC_75; GSE224952)^36^ as a representative reference, we observed a strong negative correlation (*r* = −0.943, *P* = 6.24 × 10^−13^; Fig. 5c). Across all 76 excitation references, 60 showed negative correlations, with a significant shift in the distribution of correlation coefficients below zero (median *r* = −0.459; Wilcoxon signed-rank test, *P* = 6.66 × 10^−8^; Fig. 5d). These results suggest an overall association between decreased pH-associated transcriptional patterns and neural hyperexcitation-related signatures in AUD. Results obtained using BaseSpace and the RFind-based implementation were broadly consistent, despite differences in absolute index values (Supplementary Tables 6–8).

To examine whether these associations were driven by genes shared between the pH and excitation references, we recalculated neural excitation indices after removing overlapping genes from the excitation references. Negative correlations persisted for 59 of 76 references, compared with 60 before exclusion, and the median correlation remained nearly unchanged (*r* = −0.459 in both analyses; Supplementary Fig. 5). Notably, the Human eSTIM Exc reference^36^ showed the strongest negative correlation among the 76 excitation references both before and after removal of the 20 shared genes (*r* = −0.943 and −0.910, respectively). These findings suggest that shared reference genes do not fully account for the observed inverse associations.

### Individual-level transcriptional indices reveal diagnostic differences and inverse pH–excitation associations in AUD

To determine whether the group-level associations were also evident at the individual level, we extended the RFind-based analysis to individual brain transcriptomic profiles. The analysis included 26 AUD–control comparisons from seven GEO Series, representing 134 unique individuals (71 AUD and 63 controls). For each individual, gene expression was compared with the corresponding control-group mean, using a leave-one-out approach for control subjects. The resulting directional expression profiles were compared with the pH-associated signature and 76 neural hyperexcitation-related references to calculate individual pH and neural excitation indices (Fig. 6a).

**Figure 6.**
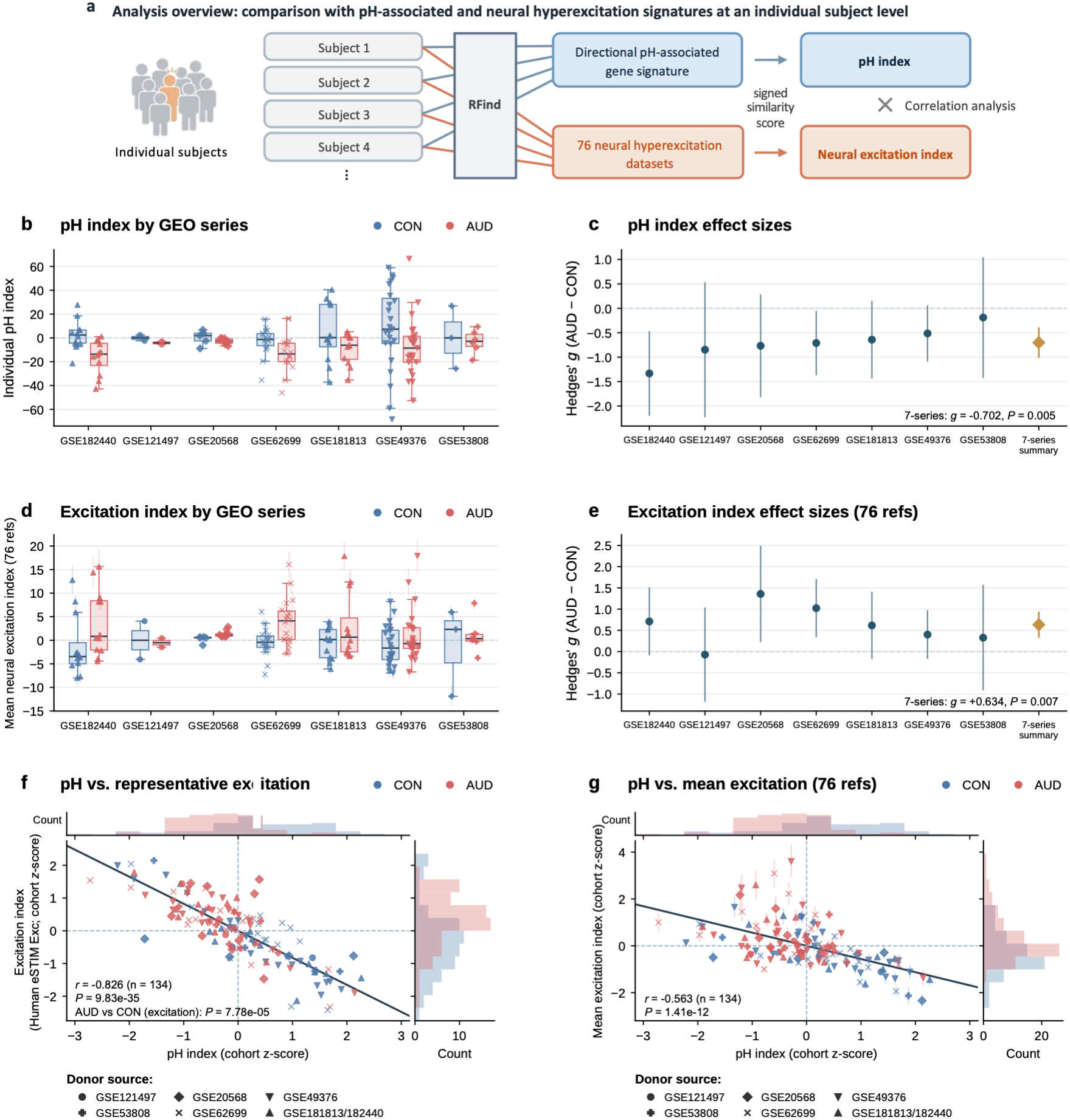
Individual-level pH-associated and neural excitation-related transcriptional signatures in alcohol use disorder. **a,** Schematic overview of the individual-level RFind-based analysis. Transcriptomic profiles from seven GEO Series comprising 26 AUD–control comparisons were used to calculate individual pH and neural excitation indices. For each individual, expression changes relative to the corresponding control-group mean were compared with the directional pH-associated reference and 76 neural hyperexcitation-related reference signatures. **b,** Distribution of individual pH indices by diagnosis across seven GEO Series. Each point represents one donor within a GEO Series. Box plots indicate medians and interquartile ranges. **c,** Hedges’ *g* for AUD–control differences in pH indices across seven GEO Series. Points and vertical lines represent series-specific effect sizes and 95% confidence intervals, respectively; the diamond indicates the pooled random-effects estimate. Negative effect sizes indicate lower pH indices in AUD. **d,** Distribution of individual mean neural excitation indices, calculated as the average of evaluable signed similarity scores across 76 references (71 for GSE20568). **e,** Hedges’ *g* for AUD–control differences in mean neural excitation indices across seven GEO Series, displayed as in c. Positive effect sizes indicate greater similarity to neural hyperexcitation-related transcriptional patterns in AUD. **f,** Association between individual pH indices and excitation indices derived from EXC_75 (GSE224952; transcriptional response of human cortical excitatory neurons to acute electrical stimulation, Human eSTIM Exc). **g,** Association between individual pH indices and mean neural excitation indices across 134 unique donors. Indices in f and g were standardized within donor sources; individuals represented in two overlapping GEO Series were consolidated. Pearson correlation coefficients are shown. Marginal histograms indicate the distribution of indices by diagnosis. Vertical error bars in g represent the standard errors of mean excitation indices across evaluable references, scaled to the standard deviation used for normalization. AUD, alcohol use disorder; CON, controls; CI, confidence interval.

Individual pH indices were generally lower in AUD subjects than in controls (Fig. 6b). Random-effects meta-analysis across the seven GEO Series revealed a significant reduction in AUD (Hedges’ *g* = −0.702, 95% CI [−1.092, −0.313], *P* = 0.005; Fig. 6c), which remained significant in the analysis of six independent donor sources (*g* = −0.690, 95% CI [−1.133, −0.247], *P* = 0.010). Using the same representative neural excitation reference derived from acutely stimulated human cortical excitatory neurons (Human eSTIM Exc; EXC_75; GSE224952)^36^, we observed a strong negative correlation between individual pH and neural excitation indices (*r* = −0.826, *P* = 9.83 × 10^−35^; Fig. 6f). The EXC_75 excitation index was also significantly higher in AUD subjects than in controls (Welch’s *t*-test, *P* = 7.78 × 10^−5^). Across all 76 excitation references, 64 showed higher mean indices in AUD subjects, with 41 showing significant increases and four showing significant decreases after multiple-testing correction (Supplementary Table 9).

To assess neural excitation-associated transcriptional patterns more broadly, we calculated the mean excitation index across the 76 references for each individual. Mean excitation indices were generally higher in AUD subjects (Fig. 6d), with a significant positive effect size across the seven GEO Series (Hedges’ *g* = 0.634, 95% CI [0.250, 1.018], *P* = 0.007; Fig. 6e). This increase remained significant across six independent donor sources (*g* = 0.674, 95% CI [0.199, 1.149], *P* = 0.015). Individual pH indices were negatively correlated with mean excitation indices across 134 unique individuals (*r* = −0.563, *P* = 1.41 × 10^−12^; Fig. 6g). This inverse association was observed within both AUD (*r* = −0.347, *P* = 0.003) and control groups (*r* = −0.684, *P* = 6.20 × 10^−10^), but was weaker in AUD (Fisher’s *z*-test, *P* = 0.00727), possibly reflecting greater biological heterogeneity in AUD. The overall inverse correlation remained significant after adjustment for donor source and diagnosis (residual correlation *r* = −0.502, stratified permutation *P* < 0.0001).

The inverse association was largely preserved after removing genes shared between the pH and excitation references. The correlation between individual pH and mean excitation indices remained negative across 134 donors (*r* = −0.482, *P* = 3.72 × 10^−9^; Supplementary Fig. 6b,c), and reference-specific correlations before and after exclusion were highly concordant (*r* = 0.951; Supplementary Fig. 6a). The association also persisted after adjustment for donor source and diagnosis (*r* = −0.412, stratified permutation *P* < 0.0001), with negative correlations retained for 54 of 76 excitation references. As in the group-level analysis, the Human eSTIM Exc reference^36^ showed the strongest negative correlation among the 76 excitation references both before and after shared-gene removal (*r* = −0.826 and −0.770, respectively), with a strong inverse association retained after adjustment for donor source and diagnosis (*r* = −0.741 after shared-gene removal). Moreover, the AUD–control difference in mean excitation indices remained significant after shared-gene removal in the meta-analysis of six independent donor sources (Hedges’ *g* = 0.664, 95% CI [0.101, 1.226], *P* = 0.029).

ROC analysis using leave-one-cohort-out cross-validation showed modest discrimination between AUD and control individuals using either the pH index (AUC = 0.716) or mean excitation index (AUC = 0.688). Combining the indices did not improve discrimination (AUC = 0.710; Supplementary Fig. 7). Similar results were obtained after shared-gene removal (AUCs = 0.716, 0.675, and 0.712, respectively).

Finally, we examined whether the transcriptomic pH and neural excitation indices were associated with measured brain pH in 37 individuals with matched cerebellar transcriptomic data (GSE181813 and GSE180722). The pH indices, standardized within each dataset, were positively correlated with measured pH (Pearson’s *r* = 0.366, *P* = 0.0261; Spearman’s *ρ* = 0.397, *P* = 0.0149; Supplementary Fig. 8a). Notably, measured brain pH was negatively correlated with both the Human eSTIM Exc index (EXC_75; *r* = −0.395, *P* = 0.0156) and the mean excitation index (*r* = −0.378, *P* = 0.0211; Supplementary Fig. 8b,c). Results of covariate-adjusted analyses are presented in Supplementary Table 13.

### Reproduction of key transcriptomic findings using an alternative pH-associated gene reference

To assess the robustness of our transcriptomic findings to the choice of pH-associated gene reference, we used the two cerebellar datasets described above to independently establish an alternative reference comprising 300 pH-associated genes (CB300; Supplementary Methods). Only 16 genes were shared between CB300 and the original reference (Supplementary Fig. 9a). Although the gene-level meta-analyses using the two references identified substantially different sets of genes (Supplementary Tables 5 and 10), the pathway-level meta-analysis using CB300 identified similar functional themes related to energy metabolism, synaptic function and neuronal maturation (Fig. 4b and Supplementary Tables 4 and 11).

To minimize circularity, we excluded datasets used to construct CB300 and those with identified donor overlap, leaving 22 AUD–control comparisons and 110 individuals for the group- and individual-level index analyses, respectively. At the group level, CB300-based pH indices were strongly correlated with those obtained using the original reference (*r* = 0.947), and their inverse associations with both Human eSTIM Exc (EXC_75) and mean excitation indices were reproduced (Supplementary Fig. 9b–e). Notably, the pattern of correlations across the 76 excitation references was highly consistent between the two pH references (*r* = 0.994; Supplementary Fig. 9f). At the individual level, CB300-based pH indices were significantly lower in AUD (Hedges’ *g* = −0.772, *P* = 0.026), strongly correlated with those obtained using the original reference (*r* = 0.848), and inversely associated with both Human eSTIM Exc (EXC_75) and mean excitation indices (Supplementary Fig. 9g–l and Supplementary Table 12). These results demonstrate the robustness of the key transcriptomic findings to the choice of pH-associated gene reference.

Together, these findings support a link between brain acidification and neural hyperexcitation in AUD, while the causal relationship remains to be determined. An integrative conceptual framework is presented in Fig. 7.

**Figure 7.**
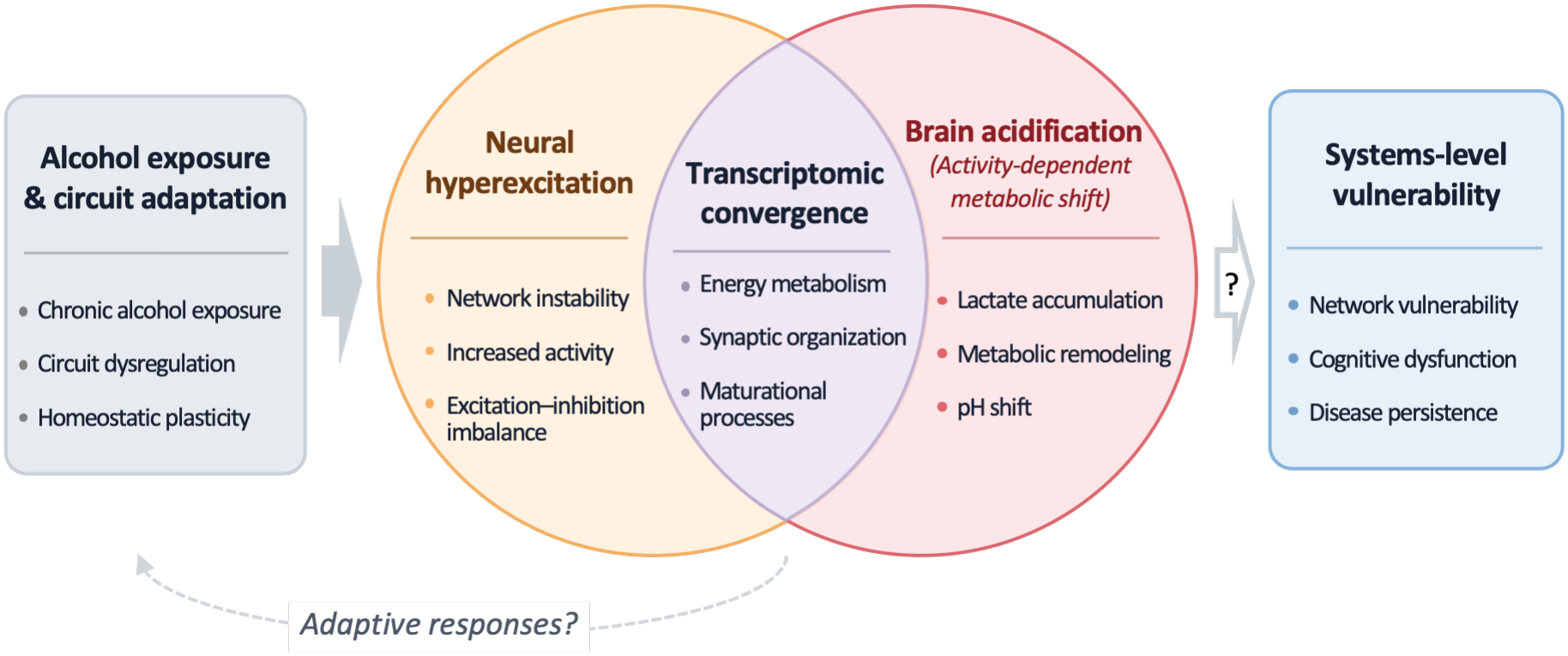
Conceptual framework linking brain acidification, neural hyperexcitation, and transcriptional alterations in AUD. Schematic model integrating the findings of this study. Meta-analysis of postmortem brain pH measurements identified reduced brain pH in AUD, while transcriptomic analyses revealed alterations in metabolic, synaptic, and maturational processes. Comparisons with neural hyperexcitation-related reference signatures further demonstrated inverse associations between pH-associated and excitation-associated transcriptional indices. These associations were complemented by inverse correlations between measured brain pH and neural excitation indices. These observations suggest potentially interconnected neurometabolic and neural activity-related alterations in AUD, with possible implications for circuit dysfunction and systems-level vulnerability. The proposed relationships are conceptual and do not establish causal or directional mechanisms.

## Discussion

This study identifies reduced postmortem brain pH as a reproducible feature of AUD, not readily explained by blood alcohol concentration at death or cirrhosis, although residual confounding cannot be excluded. Transcriptomic analyses linked decreased pH-associated patterns to metabolic, synaptic, and maturational processes and neural hyperexcitation-related signatures. At the individual level, lower pH indices and higher excitation indices in AUD, together with their associations with measured pH, suggest that brain pH may capture an integrative neurometabolic dimension in AUD (Fig. 7).

An important question is whether reduced postmortem brain pH reflects recent alcohol exposure or longer-lasting alterations. Ethanol metabolism generates acetate, and increased cerebral acetate utilization has been documented in heavy drinkers^37,38^. However, brain pH was not significantly associated with blood alcohol concentration (BAC) at death in either the study-level or tissue-source-level analyses. This argues against a simple relationship between BAC and brain pH, although BAC does not fully capture ethanol metabolism or its downstream effects.

Cirrhosis can impair lactate metabolism and cause systemic metabolic disturbances^32^. Brain pH was significantly lower in AUD individuals without cirrhosis than in controls, whereas no significant additional effect of cirrhosis was detected. Cirrhosis alone is therefore unlikely to explain the pH reduction. These observations suggest possible AUD-associated neurometabolic alterations beyond acute intoxication or documented liver disease. Whether these alterations represent sustained brain acidification in vivo remains to be determined.

These pH findings can be considered alongside several molecular abnormalities previously implicated in AUD, including altered energy metabolism^5^, synaptic dysfunction^6^, disrupted cellular maturation^7^, and extracellular matrix remodeling^33,39^. Although these processes have often been studied separately, their convergence on shared metabolic changes remains poorly understood. Our transcriptomic analysis linked decreased pH-associated patterns to energy metabolism, synaptic signaling, and developmental or morphogenetic processes. Extracellular matrix-related enrichment further suggests involvement of synaptic plasticity and neuronal maturation. These findings suggest that brain acidification may represent a common metabolic dimension associated with diverse molecular alterations in AUD.

Experimental evidence suggests that pH changes are not merely passive indicators of metabolic disturbances but can also influence neuronal function. Extracellular acidification activates proton-sensitive ion channels, modulates intracellular Ca²⁺ signaling, and affects excitatory and inhibitory synaptic transmission^40–42^. The pH-regulatory and proton-sensing mechanisms NHE5 and ASIC1a have also been implicated in dendritic spine development, neurite outgrowth, and neuronal differentiation^43–45^. Interactions between extracellular pH and extracellular matrix components have also been reported, although some evidence derives from non-neural systems^46,47^. These observations suggest potential effects on synaptic organization and neuronal maturation, although a causal role in AUD-associated transcriptional changes remains unestablished.

At the gene level, *STOM*, *ALDH1L1*, and *MAOA* were recurrently upregulated in AUD datasets in a direction consistent with decreased pH-associated patterns. *STOM* encodes stomatin, a membrane-associated regulator of acid-sensing ion channels^48^, implicating proton-sensitive signaling. *ALDH1L1*, an astrocyte-enriched enzyme involved in folate metabolism^49^, may indicate altered astrocytic metabolism. *MAOA*, a mitochondrial monoamine-catabolic enzyme, has also been implicated in alcohol dependence, with increased MAO-A binding reported in association with heavy drinking^50^. Other recurrently altered genes, including *AQP4* and *HSDL2*, further implicate water and ion homeostasis and mitochondrial metabolism. These transcriptional changes may reflect alterations in gene expression within individual cell types, changes in cellular composition, or both. These gene-level findings suggest that decreased pH-associated transcriptional changes in AUD encompass multiple neuronal and glial processes and may reflect metabolic disturbances and associated cellular responses, although whether they are adaptive or pathological remains unclear.

Extending our previous group-level transcriptomic similarity analyses^27–30^ to individual brain transcriptomes using an RFind-based approach^31^, revealed inverse pH–excitation associations that persisted after adjustment for donor source and diagnosis and were observed separately within both AUD and control groups. These signatures thus capture continuous molecular variation beyond diagnostic categories. The association in controls suggests that it is not AUD-specific, whereas AUD may involve a shift along this transcriptionally defined dimension.

The inverse association was largely preserved after removing genes shared between the pH and neural excitation references, arguing against direct reference-gene overlap as its sole explanation. The reproduction of key transcriptomic findings using an independently established pH-associated gene reference further supports their robustness. Despite the limited gene overlap between the two pH references, the functional commonalities suggest that pH-associated transcriptional patterns may reflect broader biological processes rather than changes restricted to a particular set of genes. In 37 donors, measured brain pH was positively associated with transcriptional pH indices calculated from cerebellar expression profiles, providing support for their biological relevance, consistent with earlier findings using separate acid- and alkaline-associated indices^26^. Importantly, the inverse associations of measured brain pH with neural excitation indices provide complementary evidence for a relationship between brain pH and neural hyperexcitation beyond correlations between indices derived from the same transcriptomic profiles. However, the associations with measured pH were modest. Alongside moderate diagnostic discrimination, this suggests that the indices may be more useful for characterizing continuous molecular variation than as standalone diagnostic biomarkers. As individual indices were derived using cohort-specific control profiles, the AUCs reflect group separability rather than independent diagnostic prediction performance.

The inverse pH–excitation transcriptional associations raise the possibility that increased neural activity contributes to brain acidification in AUD. Neural activation increases energy demand, glycolytic metabolism, and lactate production, providing a plausible link to decreased brain pH^18–20,51,52^. Consistent with this possibility, our previous animal study demonstrated that electroconvulsive stimulation induces decreased brain pH accompanied by increased lactate levels^20^. Furthermore, in vivo phosphorus magnetic resonance spectroscopy has shown decreased intracellular pH during experimentally induced status epilepticus^53^. Activity-dependent acidification has also been reported during physiological visual stimulation in humans, with the magnitude of acidification varying with stimulation frequency^54,55^. Consistent with these findings, a recent 9.4 T proton magnetic resonance spectroscopy study reported increased lactate levels and a concomitant decrease in estimated pH during visual stimulation^56^. However, activity-evoked pH changes have not been consistently detected across studies^57^. In this context, it is noteworthy that the transcriptional signature derived from human cortical excitatory neurons following acute electrical stimulation (Human eSTIM Exc; EXC_75)^36^ exhibited the strongest inverse associations with pH-associated transcriptional patterns among the 76 excitation references at both group and individual levels, even after shared-gene removal. These findings support a potential contribution of increased neural activity to brain acidification, although the processes underlying reduced brain pH in chronic AUD may differ from those associated with acute neural activation.

Alcohol-related changes in excitatory–inhibitory balance provide further context. Although acute ethanol exposure generally enhances inhibitory signaling, repeated alcohol exposure can induce compensatory neuroadaptations that favor neural hyperexcitability, particularly during withdrawal^58^. Alcohol-related seizures support the occurrence of hyperexcitable states in AUD^10^. Chronic ethanol exposure has also been associated with disturbances in brain glucose and lactate metabolism^59,60^. Together, alcohol-related alterations in neural activity and energy metabolism could contribute to reduced brain pH. However, the transcriptional signatures examined here do not directly measure neuronal activity, and whether neural hyperexcitation precedes or contributes causally to brain acidification in AUD remains to be established.

Several limitations should be considered. First, postmortem brain pH can be influenced by agonal and other perimortem factors^61,62^. Agonal state, smoking status, and psychiatric comorbidities could not be systematically accounted for, and limited liver pathology data precluded assessment of cirrhosis severity^63^. Although the available analyses did not identify significant associations with blood alcohol concentration or an additional effect of cirrhosis, residual confounding cannot be excluded. Postmortem measurements also cannot establish sustained brain acidification during life. Second, the brain pH and AUD transcriptomic datasets were generally obtained from different individuals or cohorts. Thus, the transcriptomic pH indices primarily reflect similarity to an externally derived pH-associated gene signature rather than direct measurements of brain pH. The neural excitation indices likewise represent transcriptional similarity to experimental hyperexcitation-related signatures rather than direct measurements of neuronal activity. Although the analysis of 37 donors supported the biological relevance of these indices, the associations with measured pH were modest and assessed only using cerebellar transcriptomic data. The associations between measured pH and neural excitation indices were sensitive to covariate adjustment (Supplementary Table 13). The relevance of neural excitation indices to chronic AUD may vary across species, brain regions, and experimental paradigms. Whether the observed alterations and pH–excitation associations are broadly shared across brain regions or preferentially associated with specific neural circuits remains to be determined. Third, the pH and neural excitation indices were calculated from the same transcriptomic profiles, raising the possibility that shared genes or correlated transcriptional programs contributed to their inverse associations. Although the associations were largely preserved after excluding genes shared between the reference signatures, contributions from broader transcriptional covariation, differences in cellular composition, and other unmeasured factors cannot be excluded. Furthermore, the neural excitation references were not fully independent, and some AUD transcriptomic comparisons involved overlapping donors. Although donor-level consolidation and sensitivity analyses were performed to address these issues, the reference-specific findings should not be interpreted as independent biological replications. Finally, the observational nature of this study precludes conclusions about causal directionality between neural hyperexcitation and brain acidification. The functional significance of reduced brain pH in AUD also remains unclear. Given cognitive impairment in AUD^2^ and the association of increased brain lactate, closely linked to decreased pH, with poorer working memory in animal models^20^, potential contributions of acidification to cognitive dysfunction warrant investigation.

Future studies combining direct measurements of brain pH, neuronal activity, and transcriptomic profiles with targeted manipulations will help clarify causality and functional significance. In summary, this study identifies reduced postmortem brain pH as a reproducible feature of AUD and demonstrates inverse associations between pH-associated and neural hyperexcitation-related transcriptional signatures at both group and individual levels. These findings suggest that brain pH, beyond its conventional use as a postmortem tissue-quality covariate, may provide a biologically informative dimension for understanding molecular heterogeneity in AUD (Fig. 7).

## Methods

### Ethics approval

This study was based exclusively on publicly available datasets; therefore, no additional ethical approval was required.

### Identification and selection of eligible postmortem brain pH datasets

We searched PubMed and the National Center for Biotechnology Information Gene Expression Omnibus (GEO) in December 2024 using the keywords *brain pH*, *postmortem*, *alcoholism*, and *alcoholics*, following PRISMA guidelines^64^. No search filters were applied. Eligible studies compared individuals with AUD and controls and provided individual-level postmortem brain pH measurements. Studies reporting pH matching between diagnostic groups or sample exclusion based on pH thresholds were excluded. Studies with potential donor overlap were evaluated using available demographic, postmortem, and tissue-source information. In addition to the study-level analyses, datasets were consolidated by tissue source to address potential non-independence. Details of dataset selection and donor consolidation are provided in the Supplementary Methods. The study selection workflow and individual-level data are presented in Fig. 1 and Supplementary Table 2, respectively.

### Statistical analysis of brain pH

Differences in brain pH between AUD and control groups were quantified using Hedges’ *g*. Random-effects meta-analyses with restricted maximum likelihood (REML) estimation were performed at both the study and tissue-source levels, using Wald and modified Hartung–Knapp inference, respectively. Between-study heterogeneity was assessed using Cochran’s *Q* and *I*², and potential small-study effects were assessed using funnel plots and Egger’s test.

To examine demographic and alcohol-related factors associated with brain pH, we performed two-way analysis of variance (ANOVA), analysis of covariance (ANCOVA), Pearson correlation analysis, and multiple linear regression. For pooled individual-level analyses, pH values were standardized within each tissue source. Associations between brain pH and blood alcohol concentration (BAC) were additionally assessed using random-effects meta-analyses of Fisher *z*-transformed Pearson correlation coefficients at the study and tissue-source levels. Discrimination between AUD and control subjects was evaluated using receiver operating characteristic (ROC) analysis with leave-one-out cross-validation of logistic regression models. Further statistical details are provided in Supplementary Methods.

### pH-associated transcriptional signature

We used pH-associated genes identified in a previous meta-analysis of human postmortem cortical transcriptomic datasets ^25^ as a surrogate transcriptional signature of brain pH variation ^26^. Genes with a meta-analysis *Q*-value < 0.001 were included, comprising 39 genes positively associated with pH and 268 genes negatively associated with pH^25^. These genes were combined into a directional reference signature for Running Fisher analyses. Positive and negative similarity indices (pH indices) indicate transcriptional patterns associated with higher and lower brain pH, respectively^26^.

### Collection of AUD and neural hyperexcitation transcriptomic datasets

We searched BaseSpace Correlation Engine (Illumina, San Diego, CA), a large-scale omics repository containing over 260,000 datasets, for brain transcriptomic datasets comparing individuals with AUD and controls using the keywords *alcohol*, *alcoholism*, and *alcoholics*. Neural hyperexcitation-related datasets were identified using the keywords *epilepsy* and *seizure*, including human epilepsy and rodent seizure models. Datasets derived from non-neuronal cell types or isolated cellular fractions were excluded. Additional datasets were obtained from mouse dentate gyrus optogenetic stimulation experiments (GSE227200)^65^, a human hippocampal epilepsy study (GSE256068), and acute electrical stimulation of human cortical tissue (GSE224952). For GSE224952, separate transcriptional signatures were generated from excitatory and inhibitory neuronal pseudobulk profiles.

For each dataset, differentially expressed genes (DEGs) were selected using fold-change thresholds (>1.2 or <1/1.2) and an unadjusted *P* < 0.05 and ranked by the magnitude and direction of expression changes. For RFind-based cross-species comparisons, gene identifiers were matched without regard to letter case. The resulting collection comprised 26 AUD transcriptomic datasets and 76 neural hyperexcitation-related reference signatures (Supplementary Table 3). Details of reference preparation are provided in Supplementary Methods.

### Pathway- and gene-level meta-analysis of AUD- and pH-associated transcriptional signatures

The 26 AUD brain transcriptomic datasets and the directional pH-associated gene signature were jointly analyzed using the meta-analysis functions of BaseSpace Correlation Engine, based on the Running Fisher algorithm^35^. Pathway-level analysis identified Gene Ontology (GO) terms and MSigDB canonical pathways recurrently enriched across the input profiles. Gene-level analysis identified genes showing recurrent expression changes in AUD consistent with decreased pH-associated transcriptional patterns. These analyses were used to characterize shared biological processes and molecular alterations across AUD- and pH-associated transcriptional profiles.

### Group-level assessment of pH and neural excitation indices

We initially performed exploratory analyses of directional transcriptomic similarity using the Running Fisher algorithm implemented in BaseSpace Correlation Engine^35^. The analyses presented in Fig. 5 were subsequently performed using a Python implementation of the RFind-based Running Fisher algorithm^31^. Upregulated and downregulated genes were ranked separately, retaining up to 500 genes per direction. Signed similarity indices were calculated by subtracting the Running Fisher scores for discordant gene regulation from those for concordant regulation.

Each of the 26 AUD transcriptomic datasets was compared with the directional pH-associated reference and each of the 76 neural hyperexcitation-related references to calculate pH and neural excitation indices, respectively. Pearson correlation coefficients between the two indices were calculated across the 26 AUD datasets for each excitation reference. The distributions of pH indices and correlation coefficients were evaluated against zero using two-sided Wilcoxon signed-rank tests. Details of the scoring algorithm and robustness analyses are provided in Supplementary Methods. Results obtained using both approaches are presented in Supplementary Tables 6–8.

### Individual-level assessment of pH and neural excitation indices

Individual-level analyses included 26 AUD–control transcriptomic comparisons from seven GEO Series, representing 134 unique individuals (71 AUD and 63 controls). For each individual, gene expression was compared with the corresponding control-group mean on a linear scale, using a leave-one-out approach for control individuals. Genes with fold changes >1.2 or <1/1.2 were ranked separately, retaining up to 500 genes per direction (100 for GSE20568). These directional gene lists were compared with the pH-associated reference and each of the 76 neural hyperexcitation-related references using the RFind-based approach described above^31^. The mean neural excitation index was calculated across all evaluable excitation references.

Repeated observations from the same donor were consolidated within each GEO Series. Differences between AUD and control groups were quantified using Hedges’ *g* and evaluated by random-effects meta-analysis with REML estimation and modified Hartung–Knapp inference. To account for donor overlap between GSE181813 and GSE182440, additional meta-analyses were performed across six independent donor sources.

For pooled correlation analyses, indices from overlapping series were averaged for each shared donor before standardization within each of the six independent donor sources. Pearson correlations between pH and neural excitation indices were examined across all individuals, within diagnostic groups, and after adjustment for donor source and diagnosis using stratified permutation testing. Discrimination between AUD and control subjects was evaluated by ROC analysis using logistic regression with leave-one-cohort-out cross-validation across the six independent donor sources. Details of data processing, donor consolidation, and statistical analyses are provided in Supplementary Methods.

### Sensitivity analyses for overlapping reference genes

To assess the influence of shared reference genes on pH–excitation associations, genes present in the pH-associated reference were removed from each of the 76 neural excitation references before selecting ranked gene lists. The pH-associated reference, AUD expression profiles, and other scoring parameters remained unchanged. Neural excitation indices were recalculated, and correlation, diagnostic group comparison, and ROC analyses were repeated using the same statistical procedures.

### Associations of measured brain pH with individual pH and neural excitation indices

Donor-matched brain pH measurements and cerebellar transcriptomic data were available for 24 individuals in GSE181813 (RNA-seq) and 16 individuals in GSE180722 (microarray)^66^. Although the anatomical source of the pH measurements was not explicitly reported, the tissue bank’s documented protocol uses cerebellar tissue for pH determination^67^. Three individuals in GSE180722 who potentially overlapped with those in GSE181813 based on diagnosis, sex, PMI, and brain pH were excluded. Individual pH and neural excitation indices were calculated as described above and standardized within each dataset. Associations of measured brain pH with pH indices, Human eSTIM Exc indices (EXC_75), and mean neural excitation indices were assessed across the resulting 37 individuals (19 AUD and 18 controls) using Pearson and Spearman correlation analyses. Partial Pearson correlation analyses were also performed to assess the influence of covariates (GEO series, diagnosis, sex, and PMI).

## Use of AI tools

ChatGPT (OpenAI) was used to assist with the development and verification of analysis and visualization code, as well as English language editing.

## Data Availability

The individual-level postmortem brain pH data analyzed in this study are provided in Supplementary Table 2. All transcriptomic datasets analyzed in this study were obtained from previously published studies and publicly available repositories. The sources, accession numbers, and relevant references for these datasets are listed in Supplementary Table 3.

## Code Availability

Custom scripts used for data processing, statistical analyses, and RFind-based transcriptomic analyses, together with the associated data and documentation, are available on Zenodo (https://doi.org/10.5281/zenodo.24548283).

## Acknowledgements

The study was supported by JSPS KAKENHI (Grant Numbers JP20H00522, JP26870686, JP25430077, and JP25242078) and MEXT Promotion of Distinctive Joint Research Center Program (Grant Numbers FY2018-2020 JPMXP0618217663 and FY2021-2023 JPMXP0621467949).

## Author information

### Authors and Affiliations

Division of Systems Medical Science, Center for Medical Science, Fujita Health University, Toyoake, Japan

Hideo Hagihara, Tomoyuki Murano & Tsuyoshi Miyakawa

### Contributions

H.H. and T.Miyakawa conceived the study. H.H. performed the data searches and analyses. T.Murano provided critical methodological input on the RFind-based analyses. H.H. and T.Miyakawa drafted and revised the manuscript. All authors approved the final version of the manuscript.

### Corresponding authors

Correspondence to Hideo Hagihara or Tsuyoshi Miyakawa.

## Supplementary information

Supplementary Information (Supplementary Table 1, Figs. 1–9, and Methods)

Supplementary Tables (Supplementary Tables 2–13)

## References

1. Glantz, M. D. et al. The epidemiology of alcohol use disorders cross-nationally: Findings from the World Mental Health Surveys. Addict. Behav. 102, 106128 (2020).

2. Schuckit, M. A. Alcohol-use disorders. The Lancet 373, 492–501 (2009).

3. Rehm, J. et al. Global burden of disease and injury and economic cost attributable to alcohol use and alcohol-use disorders. The Lancet 373, 2223–2233 (2009).

4. World Health Organization. Alcohol. https://www.who.int/news-room/fact-sheets/detail/alcohol (2024).

5. Hernández-Rubio, A. et al. Metabolomics in the study of alcohol use disorder: a systematic review. Psychiatry Res. 353, 116766 (2025).

6. Burnett, E. J., Chandler, L. J. & Trantham-Davidson, H. Glutamatergic plasticity and alcohol dependence-induced alterations in reward, affect and cognition. Prog. Neuropsychopharmacol. Biol. Psychiatry 65, 309–320 (2016).

7. Murano, T., Koshimizu, H., Hagihara, H. & Miyakawa, T. Transcriptomic immaturity of the hippocampus and prefrontal cortex in patients with alcoholism. Sci. Rep. 7, 44531 (2017).

8. Naim-Feil, J. et al. Cortical inhibition within motor and frontal regions in alcohol dependence post-detoxification: A pilot TMS-EEG study. World J. Biol. Psychiatry Off. J. World Fed. Soc. Biol. Psychiatry 17, 547–556 (2016).

9. Peng, S.-Y. et al. Reduced motor cortex GABABR function following chronic alcohol exposure. Mol. Psychiatry 26, 383–395 (2021).

10. Hillbom, M., Pieninkeroinen, I. & Leone, M. Seizures in alcohol-dependent patients: epidemiology, pathophysiology and management. CNS Drugs 17, 1013–1030 (2003).

11. Olsen, R. W. & Liang, J. Role of GABAA receptors in alcohol use disorders suggested by chronic intermittent ethanol (CIE) rodent model. Mol. Brain 10, 45 (2017).

12. Hagihara, H. et al. Decreased brain pH as a shared endophenotype of psychiatric disorders. Neuropsychopharmacology 43, 459–468 (2018).

13. Hagihara, H. & Miyakawa, T. Decreased Brain pH Correlated With Progression of Alzheimer Disease Neuropathology: A Systematic Review and Meta-Analyses of Postmortem Studies. Int. J. Neuropsychopharmacol. 27, pyae047 (2024).

14. Hagihara, H. & Miyakawa, T. Postmortem evidence of decreased brain pH in major depressive disorder: a systematic review and meta-analysis. Transl. Psychiatry 14, 460 (2024).

15. Dogan, A. E., Yuksel, C., Du, F., Chouinard, V.-A. & Öngür, D. Brain lactate and pH in schizophrenia and bipolar disorder: a systematic review of findings from magnetic resonance studies. Neuropsychopharmacology 43, 1681–1690 (2018).

16. Pruett, B. S. & Meador-Woodruff, J. H. Evidence for altered energy metabolism, increased lactate, and decreased pH in schizophrenia brain: A focused review and meta-analysis of human postmortem and magnetic resonance spectroscopy studies. Schizophr. Res. 223, 29–42 (2020).

17. Halim, N. D. et al. Increased lactate levels and reduced pH in postmortem brains of schizophrenics: medication confounds. J. Neurosci. Methods 169, 208–213 (2008).

18. Barros, L. F. Metabolic signaling by lactate in the brain. Trends Neurosci. 36, 396–404 (2013).

19. Pellerin, L. & Magistretti, P. J. Glutamate uptake into astrocytes stimulates aerobic glycolysis: a mechanism coupling neuronal activity to glucose utilization. Proc. Natl. Acad. Sci. 91, 10625–10629 (1994).

20. Hagihara, H. et al. Large-scale animal model study uncovers altered brain pH and lactate levels as a transdiagnostic endophenotype of neuropsychiatric disorders involving cognitive impairment. eLife 12, RP89376 (2024).

21. Johnson, E. C. et al. Investigation of convergent and divergent genetic influences underlying schizophrenia and alcohol use disorder. Psychol. Med. 53, 1196–1204 (2023).

22. Kushwaha, A. et al. Assessment of memory deficits in psychiatric disorders: A systematic literature review. J. Neurosci. Rural Pract. 15, 182–193 (2024).

23. National Institute on Alcohol Abuse and Alcoholism. Mental Health Issues: Alcohol Use Disorder and Common Co-occurring Conditions. https://www.niaaa.nih.gov/health-professionals-communities/core-resource-on-alcohol/mental-health-issues-alcohol-use-disorder-and-common-co-occurring-conditions (2025).

24. Wingo, T. S. et al. Shared mechanisms across the major psychiatric and neurodegenerative diseases. Nat. Commun. 13, 4314 (2022).

25. Mistry, M. & Pavlidis, P. A cross-laboratory comparison of expression profiling data from normal human postmortem brain. Neuroscience 167, 384–395 (2010).

26. Hagihara, H., Murano, T. & Miyakawa, T. The gene expression patterns as surrogate indices of pH in the brain. Front. Psychiatry 14, 1151480 (2023).

27. Murano, T., Hagihara, H., Tajinda, K., Matsumoto, M. & Miyakawa, T. Transcriptomic immaturity inducible by neural hyperexcitation is shared by multiple neuropsychiatric disorders. Commun. Biol. 2, 32 (2019).

28. Naganishi, S., Hagihara, H. & Miyakawa, T. Gene Expression Signatures of Immaturity, Decreased pH, and Neural Hyperexcitation in the Hippocampus of Alzheimer’s Disease Model Mice. Neuropsychopharmacol. Rep. 45, e70001 (2025).

29. Hagihara, H. et al. Hyper-maturity and accelerated aging in the hippocampus of mouse models of neuropsychiatric disorders with anxiety-like behavior. Neuropsychopharmacol. Off. Publ. Am. Coll. Neuropsychopharmacol. 51, 856–867 (2026).

30. Chatzigiannis, M. M., Hagihara, H. & Miyakawa, T. Sleep Deprivation and Neuronal Hyperexcitation Share Transcriptomic Signatures. Neuropsychopharmacol. Rep. 46, e70150 (2026).

31. Murano, T. & Miyakawa, T. RFind-sc maps single cells onto biological axes defined by external gene signatures. bioRxiv 10.21.759514 (2026) doi:10.64898/2026.10.21.759514.

32. Jeppesen, J. B., Mortensen, C., Bendtsen, F. & Møller, S. Lactate metabolism in chronic liver disease. Scand. J. Clin. Lab. Invest. 73, 293–299 (2013).

33. Lasek, A. W. Effects of Ethanol on Brain Extracellular Matrix: Implications for Alcohol Use Disorder. Alcohol. Clin. Exp. Res. 40, 2030–2042 (2016).

34. Fawcett, J. W., Oohashi, T. & Pizzorusso, T. The roles of perineuronal nets and the perinodal extracellular matrix in neuronal function. Nat. Rev. Neurosci. 20, 451–465 (2019).

35. Kupershmidt, I. et al. Ontology-based meta-analysis of global collections of high-throughput public data. PLoS ONE 5, e13066 (2010).

36. Chatterjee, S., et al. The gene expression signature of electrical stimulation in the human brain. bioRxiv 2023.09.21.558812 (2024) doi:10.1101/2023.09.21.558812.

37. Jin, S. et al. Brain ethanol metabolism by astrocytic ALDH2 drives the behavioural effects of ethanol intoxication. Nat. Metab. 3, 337–351 (2021).

38. Jiang, L. et al. Increased brain uptake and oxidation of acetate in heavy drinkers. J. Clin. Invest. 123, 1605–1614 (2013).

39. Chen, H., He, D. & Lasek, A. W. Repeated Binge Drinking Increases Perineuronal Nets in the Insular Cortex. Alcohol. Clin. Exp. Res. 39, 1930–1938 (2015).

40. Yermolaieva, O., Leonard, A. S., Schnizler, M. K., Abboud, F. M. & Welsh, M. J. Extracellular acidosis increases neuronal cell calcium by activating acid-sensing ion channel 1a. Proc. Natl. Acad. Sci. U. S. A. 101, 6752–6757 (2004).

41. Jang, I.-S., Nakamura, M., Kubota, H., Noda, M. & Akaike, N. Extracellular pH modulation of excitatory synaptic transmission in hippocampal CA3 neurons. J. Neurophysiol. 123, 2426–2436 (2020).

42. Zhou, C., Xiao, C., Deng, C. & Hong Ye, J. Extracellular proton modulates GABAergic synaptic transmission in rat hippocampal CA3 neurons. Brain Res. 1145, 213–220 (2007).

43. Diering, G. H., Mills, F., Bamji, S. X. & Numata, M. Regulation of dendritic spine growth through activity-dependent recruitment of the brain-enriched Na^+^/H^+^ exchanger NHE5. Mol. Biol. Cell 22, 2246–2257 (2011).

44. Zha, X., Wemmie, J. A., Green, S. H. & Welsh, M. J. Acid-sensing ion channel 1a is a postsynaptic proton receptor that affects the density of dendritic spines. Proc. Natl. Acad. Sci. U. S. A. 103, 16556–16561 (2006).

45. O’Bryant, Z. et al. Acid Sensing Ion Channels (ASICs) in NS20Y cells – potential role in neuronal differentiation. Mol. Brain 9, 68 (2016).

46. Razaq, S., Wilkins, R. J. & Urban, J. P. G. The effect of extracellular pH on matrix turnover by cells of the bovine nucleus pulposus. Eur. Spine J. 12, 341–349 (2003).

47. Kubo, A., Katanosaka, K. & Mizumura, K. Extracellular matrix proteoglycan plays a pivotal role in sensitization by low pH of mechanosensitive currents in nociceptive sensory neurones. J. Physiol. 590, 2995–3007 (2012).

48. Price, M. P., Thompson, R. J., Eshcol, J. O., Wemmie, J. A. & Benson, C. J. Stomatin modulates gating of acid-sensing ion channels. J. Biol. Chem. 279, 53886–53891 (2004).

49. Cahoy, J. D. et al. A Transcriptome Database for Astrocytes, Neurons, and Oligodendrocytes: A New Resource for Understanding Brain Development and Function. J. Neurosci. 28, 264–278 (2008).

50. Matthews, B. A. et al. Greater Monoamine Oxidase A Binding in Alcohol Dependence. Biol. Psychiatry 75, 756–764 (2014).

51. Chesler, M. Regulation and modulation of pH in the brain. Physiol. Rev. 83, 1183–1221 (2003).

52. During, M. J., Fried, I., Leone, P., Katz, A. & Spencer, D. D. Direct measurement of extracellular lactate in the human hippocampus during spontaneous seizures. J. Neurochem. 62, 2356–2361 (1994).

53. Petroff, O. A. C., Prichard, J. W., Behar, K. L., Alger, J. R. & Shulman, R. G. In vivo phosphorus nuclear magnetic resonance spectroscopy in status epilepticus. Ann. Neurol. 16, 169–177 (1984).

54. Magnotta, V. A. et al. Detecting activity-evoked pH changes in human brain. Proc. Natl. Acad. Sci. 109, 8270–8273 (2012).

55. Heo, H.-Y., Wemmie, J., Thedens, D. & Magnotta, V. A. Evaluation of activity-dependent functional pH and T1ρ response in the visual cortex. NeuroImage 95, 336–343 (2014).

56. Dorst, J., Borbath, T., Landheer, K., Avdievich, N. & Henning, A. Simultaneous detection of metabolite concentration changes, water BOLD signal and pH changes during visual stimulation in the human brain at 9.4T. J. Cereb. Blood Flow Metab. 42, 1104–1119 (2022).

57. van de Bank, B. L., Maas, M. C., Bains, L. J., Heerschap, A. & Scheenen, T. W. J. Is visual activation associated with changes in cerebral high-energy phosphate levels? Brain Struct. Funct. 223, 2721–2731 (2018).

58. Abrahao, K. P., Salinas, A. G. & Lovinger, D. M. Alcohol and the Brain: Neuronal Molecular Targets, Synapses, and Circuits. Neuron 96, 1223–1238 (2017).

59. Enculescu, C. et al. Proteomics Reveals Profound Metabolic Changes in the Alcohol Use Disorder Brain. ACS Chem. Neurosci. 10, 2364–2373 (2019).

60. Lindberg, D., Ho, A. M. C., Peyton, L. & Choi, D.-S. Chronic ethanol exposure disrupts lactate and glucose homeostasis and induces dysfunction of the astrocyte-neuron lactate shuttle in the brain. Alcohol. Clin. Exp. Res. 43, 1838 (2019).

61. Tomita, H. et al. Effect of agonal and postmortem factors on gene expression profile: quality control in microarray analyses of postmortem human brain. Biol. Psychiatry 55, 346–352 (2004).

62. Li, J. Z. et al. Systematic changes in gene expression in postmortem human brains associated with tissue pH and terminal medical conditions. Hum. Mol. Genet. 13, 609–616 (2004).

63. Sheedy, D., Say, M., Stevens, J., Harper, C. G. & Kril, J. J. Influence of liver pathology on markers of postmortem brain tissue quality. Alcohol. Clin. Exp. Res. 36, 55–60 (2012).

64. Page, M. J. et al. The PRISMA 2020 statement: An updated guideline for reporting systematic reviews. Int. J. Surg. 88, 105906 (2021).

65. Murano, T. et al. Repetitive neuronal activation regulates cellular maturation state via nuclear reprogramming. Nat. Commun. 17, 5881 (2026).

66. Lim, Y. et al. Exploration of alcohol use disorder-associated brain miRNA-mRNA regulatory networks. Transl. Psychiatry 11, 504 (2021).

67. Stevens, J. et al. An Australian brain bank and the future of alcohol and major neuropsychiatric disorders research. Front. Neurol. 17, 1746346 (2026).

