## Supplementary Information for "Lower brain pH is linked to neural hyperexcitation in alcohol use disorder"


- **Supplementary Table 1**
- **Supplementary Figure 1**
- **Supplementary Figure 2**
- **Supplementary Figure 3**
- **Supplementary Figure 4**
- **Supplementary Figure 5**
- **Supplementary Figure 6**
- **Supplementary Figure 7**
- **Supplementary Figure 8**
- **Supplementary Figure 9**
- **Supplementary Methods**
- **Supplementary References**

**Supplementary Table 1. Summary of postmortem brain pH datasets in AUD**

| Dataset | pH (CON / AUD; Mean ± SEM) | N (CON / AUD) | *P*-value | Significance | Reference |
|---|---|---|---|---|---|
| Alexander-Kaufman 2006 | 6.57 ± 0.055 / 6.47 ± 0.044 | 10 / 15 | 0.193 | | [1] |
| Bach 2014 | 6.59 ± 0.059 / 6.66 ± 0.052 | 14 / 16 | 0.373 | | [2] |
| Bazov 2013 | 6.47 ± 0.080 / 6.52 ± 0.041 | 14 / 14 | 0.546 | | [3] |
| Bazov 2018_TP | 6.63 ± 0.033 / 6.50 ± 0.042 | 55 / 53 | 0.0151 | * | [4] |
| Bazov 2018_MN | 6.62 ± 0.035 / 6.54 ± 0.045 | 50 / 42 | 0.172 | | [5] |
| Coleman 2018 | 6.63 ± 0.090 / 6.56 ± 0.076 | 10 / 10 | 0.522 | | [6] |
| GSE44456 | 6.56 ± 0.050 / 6.43 ± 0.070 | 19 / 20 | 0.169 | | [7] |
| GSE180722 | 6.70 ± 0.078 / 6.57 ± 0.091 | 8 / 8 | 0.27 | | [8] |
| GSE181982 | 6.57 ± 0.091 / 6.60 ± 0.072 | 12 / 12 | 0.826 | | [8] |
| Hansson 2018 | 6.63 ± 0.053 / 6.38 ± 0.102 | 13 / 13 | 0.0381 | * | [9] |
| Hermann 2017 | 6.63 ± 0.038 / 6.45 ± 0.056 | 41 / 42 | 0.00975 | ** | [10] |
| Hirth 2016 | 6.63 ± 0.038 / 6.51 ± 0.052 | 39 / 30 | 0.0518 | | [11] |
| Jin 2014_1 | 6.66 ± 0.054 / 6.54 ± 0.041 | 9 / 9 | 0.102 | | [12] |
| Jin 2014_2 | 6.50 ± 0.049 / 6.49 ± 0.057 | 21 / 19 | 0.917 | | [13] |
| Jope 1998 | 6.59 ± 0.119 / 6.52 ± 0.142 | 6 / 6 | 0.701 | | [14] |
| Le Maître 2018 | 6.54 ± 0.056 / 6.25 ± 0.076 | 16 / 17 | 0.00503 | ** | [15] |
| Lee 2017 | 6.67 ± 0.048 / 6.57 ± 0.114 | 16 / 11 | 0.369 | | [16] |
| Miguel-Hidalgo 2002 | 6.73 ± 0.036 / 6.70 ± 0.046 | 21 / 17 | 0.647 | | [17] |
| Mulholland 2023 | 6.75 ± 0.060 / 6.60 ± 0.068 | 14 / 14 | 0.105 | | [18] |
| Okvist 2007 | 6.47 ± 0.075 / 6.46 ± 0.069 | 15 / 15 | 0.912 | | [19] |
| Rasool 2024 | 6.52 ± 0.091 / 6.66 ± 0.066 | 17 / 17 | 0.237 | | [20] |
| Rubio-Araiz 2016 | 6.66 ± 0.051 / 6.59 ± 0.085 | 15 / 9 | 0.458 | | [21] |
| Taqi 2011 | 6.52 ± 0.066 / 6.52 ± 0.041 | 14 / 14 | 0.964 | | [22] |
| Teng 2023 | 6.81 ± 0.101 / 6.73 ± 0.141 | 16 / 11 | 0.617 | | [23] |
| Underwood 2008 | 6.68 ± 0.054 / 6.54 ± 0.061 | 17 / 25 | 0.125 | | [24] |
| Vetreno 2021 | 6.64 ± 0.091 / 6.56 ± 0.073 | 10 / 10 | 0.502 | | [25] |

Note: *P*-values are two-sided Student's t-tests (equal variance), unadjusted for multiple testing; *$P < 0.05$, **$P < 0.01$.

### Supplementary Figures

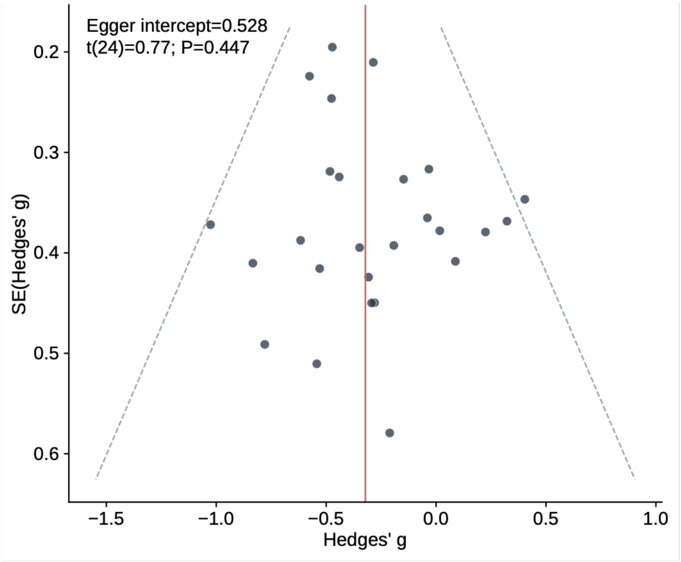


**Supplementary Figure 1. Funnel plot assessing potential small-study effects in the brain pH meta-analysis.** Funnel plot of the 26 study-level comparisons included in the meta-analysis. Each point represents one comparison, plotted according to its standardized mean difference (Hedges' *g*) and standard error. Funnel-plot asymmetry was evaluated using Egger's regression test. SMD, standardized mean difference; SE, standard error.

| DATASET / SOURCE | AUD / CON | SMD | SE | WEIGHT | FOREST PLOT | HEDGES' g [95% CI] |
| --- | --- | --- | --- | --- | --- | --- |
| Stockholm forensic medicine | 17 / 16 | −1.026 | 0.372 | 5.0% | | −1.03 [−1.76, −0.30] |
| Pittsburgh coroner’s office | 25 / 17 | −0.483 | 0.319 | 6.8% | | −0.48 [−1.11, 0.14] |
| NSW Brain Tissue Resource Centre | 199 / 214 | −0.270 | 0.099 | 70.7% | | −0.27 [−0.46, −0.08] |
| Cuyahoga County Coroner’s Office | 22 / 26 | −0.187 | 0.290 | 8.2% | | −0.19 [−0.76, 0.38] |
| New York State Psychiatric Institute | 31 / 24 | −0.052 | 0.272 | 9.4% | | −0.05 [−0.58, 0.48] |
| **Random-effects model** | **294 / 297** | **−0.295** | 0.095 | **100%** | | **−0.29 [−0.56, −0.03]** |

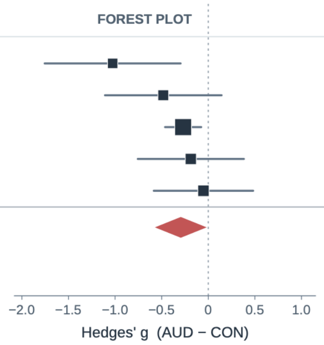



5 comparisons • AUD n=294, CON n=297 • P=0.036 • $I^2$=23.3% • REML; Hartung–Knapp 95% CI

Random-effects weights (inverse variance); pooled confidence interval uses Hartung–Knapp inference.

S**upplementary Figure 2. Tissue-source-level sensitivity meta-analysis of postmortem brain pH in AUD.** Forest plot showing a random-effects meta-analysis of brain pH differences between AUD and control individuals across five independent tissue sources. Individual donor records were consolidated within tissue sources to minimize potential overlap among study-level comparisons, yielding 591 individuals (294 AUD and 297 controls). Effect sizes are expressed as Hedges' *g* with 95% confidence intervals. The pooled effect was estimated using restricted maximum likelihood (REML) with modified Hartung–Knapp inference. Negative values indicate lower brain pH in AUD. AUD, alcohol use disorder; CI, confidence interval.

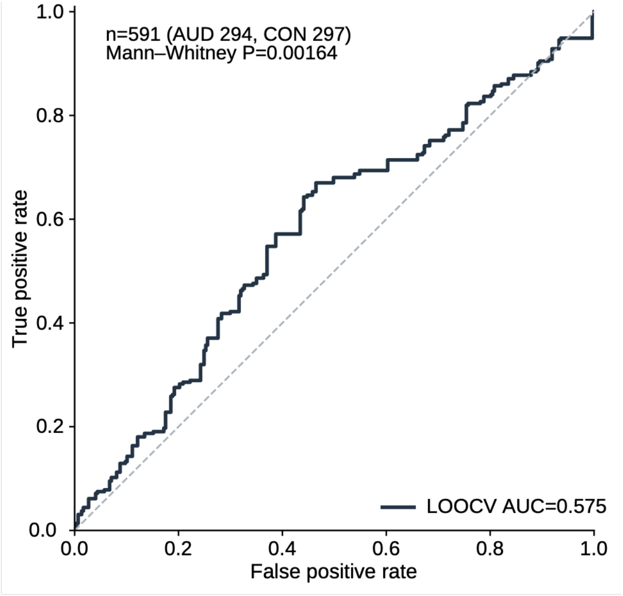


**Supplementary Figure 3. Classification performance of postmortem brain pH for distinguishing AUD from controls.** Receiver operating characteristic (ROC) curve based on logistic regression using tissue-source-standardized brain pH, evaluated by leave-one-out cross-validation (LOOCV). The analysis included 591 individuals (294 AUD and 297 controls). The dashed diagonal indicates chance-level discrimination (AUC = 0.5). The displayed *P*-value was obtained using a two-sided Mann–Whitney *U* test comparing held-out predicted probabilities between AUD and control groups. AUD, alcohol use disorder; AUC, area under the curve.

| SOURCE | N | WT | z | FOREST | z [95% CI] |
| --- | --- | --- | --- | --- | --- |
| Stockholm forensic medicine | 33 | 10.7% | -0.144 | | -0.144 [-0.502, 0.214] |
| New York State Psychiatric Institute | 30 | 9.6% | -0.124 | | -0.124 [-0.501, 0.254] |
| Pittsburgh coroner office | 42 | 13.9% | -0.089 | | -0.089 [-0.403, 0.225] |
| NSW Brain Tissue Resource Centre | 143 | 49.8% | 0.000 | | 0.000 [-0.165, 0.166] |
| Cuyahoga County Coroner Office | 48 | 16.0% | 0.082 | | 0.082 [-0.210, 0.374] |
| **Pooled (Fisher z)** | **296** | **100%** | **-0.026** | | **-0.026 [-0.143, 0.091]** |

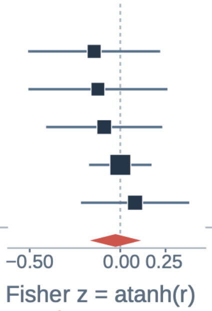


Pooled Fisher z = -0.026 [-0.143, 0.091]; P = 0.658; back-transformed r = -0.026

**Supplementary Figure 4. Tissue-source-level meta-analysis of the association between brain pH and blood alcohol concentration.** Forest plot showing correlations between postmortem brain pH and blood alcohol concentration (BAC) across five independent tissue sources (296 individuals). Pearson correlation coefficients were Fisher $z$-transformed and combined using random-effects meta-analysis with restricted maximum likelihood (REML) estimation. Points and horizontal lines represent source-specific estimates and their 95% confidence intervals, respectively. The pooled estimate is shown at the bottom. Brain pH values were standardized within tissue sources. CI, confidence interval.

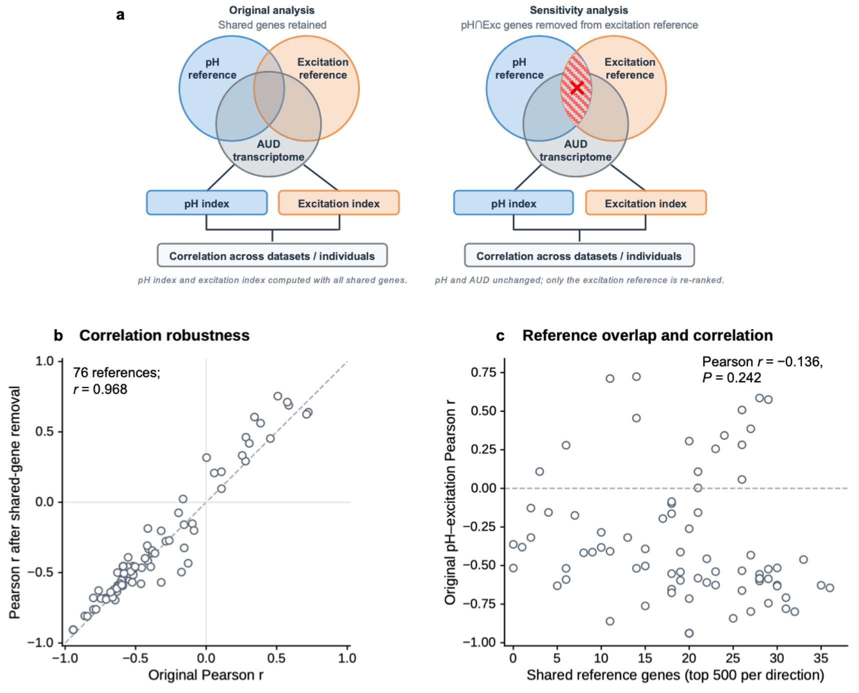


**Supplementary Figure 5. Sensitivity of group-level pH–excitation associations to shared reference genes. a,** Schematic overview of the sensitivity analysis. Genes shared between the pH-associated and neural excitation reference signatures were removed from each excitation reference before selecting ranked genes. The pH reference and AUD transcriptomic profiles remained unchanged. **b,** Comparison of original and recalculated Pearson correlation coefficients between pH and neural excitation indices across 26 AUD transcriptomic comparisons for each of the 76 excitation references. The dashed diagonal indicates equality. Negative correlations were observed for 60 references before exclusion and 59 afterward, with a median r of −0.459 in both analyses. Correlations before and after exclusion were highly concordant ($r = 0.968$). **c,** Relationship between the number of genes shared with the pH reference among the original top-ranked excitation genes (up to 500 per direction) and the original pH–excitation correlation coefficients. Pearson and Spearman correlation analyses were performed. Results across the 76 potentially non-independent reference signatures were interpreted as exploratory. AUD, alcohol use disorder.

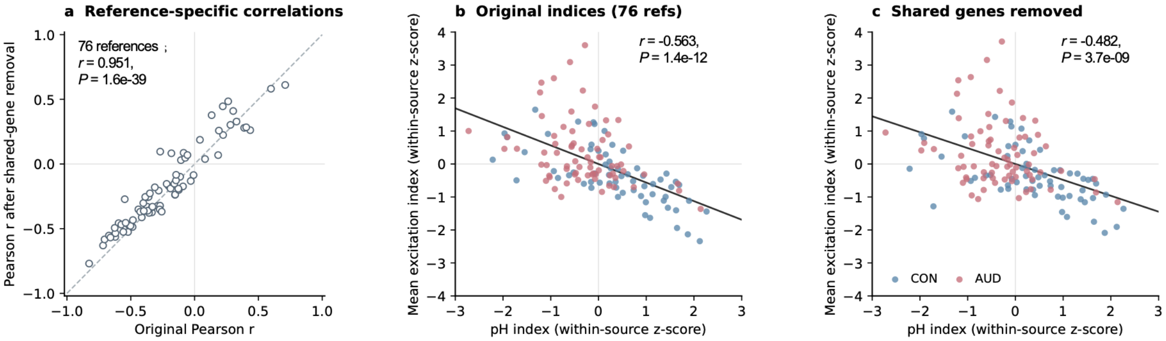


**Supplementary Figure 6. Sensitivity of individual-level pH–excitation associations to shared reference genes. a,** Comparison of Pearson correlation coefficients between individual pH indices and each of the 76 excitation reference indices before and after removing genes shared with the pH-associated reference. The dashed diagonal indicates equality. Correlations before and after exclusion were highly concordant ($r = 0.951$). Negative correlations were observed for 60 of 76 references before exclusion and 54 of 76 afterward. **b, c,** Associations between individual pH indices and mean neural excitation indices before (b) and after (c) shared-gene removal across 134 unique donors. Both indices were standardized within donor sources, and the 24 donors represented in both GSE181813 and GSE182440 were counted once. The unadjusted Pearson correlations were $r = -0.563$ and $-0.482$, respectively. After adjustment for donor source and diagnosis, the association remained negative ($r = -0.412$ after exclusion; two-sided stratified permutation $P < 0.0001$, 20,000 permutations). GSE20568 contributed 15 donors with 71 evaluable excitation references and individual expression lists limited to 100 genes per direction. AUD, alcohol use disorder; CON, controls.

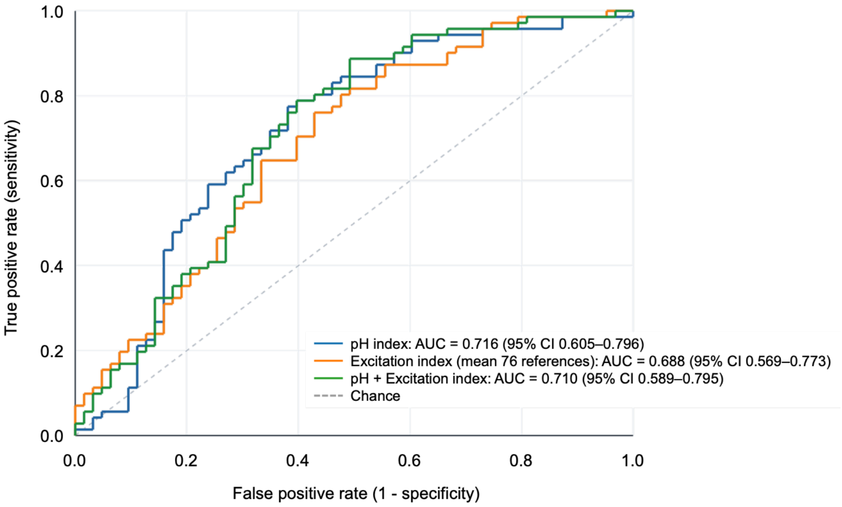


**Supplementary Figure 7. Classification performance of individual pH and neural excitation indices in alcohol use disorder.** Receiver operating characteristic (ROC) curves comparing logistic regression models using the pH index alone, the mean neural excitation index across evaluable references, or both indices. Models were evaluated by leave-one-cohort-out cross-validation across six independent donor sources comprising 134 unique individuals (71 AUD and 63 controls). Areas under the curve (AUCs) were 0.716 (95% CI [0.605, 0.796]) for the pH index, 0.688 (95% CI [0.569, 0.773]) for the mean excitation index, and 0.710 (95% CI [0.589, 0.795]) for the combined model. Confidence intervals were estimated using 1,000 stratified bootstrap replicates. The diagonal indicates chance-level discrimination. AUD, alcohol use disorder; CI, confidence interval. Because index calculation used cohort-specific control profiles, including those from the held-out cohort, the AUCs reflect group separability rather than independent diagnostic prediction performance.

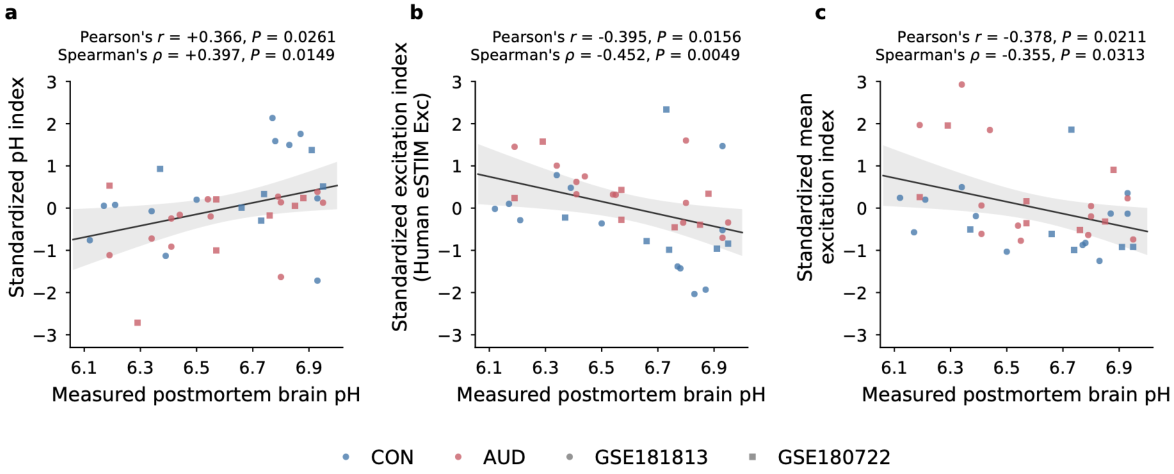



**Supplementary Figure 8. Associations of measured brain pH with cerebellum-derived pH and neural excitation indices.** Scatterplots showing associations of measured postmortem brain pH with transcriptional pH indices (a), neural excitation indices derived from Human eSTIM Exc (EXC_75; b), and mean neural excitation indices across the 76 references (c). Indices were standardized within each dataset. All panels include the same 37 donors (19 AUD and 18 controls) from GSE181813 (RNA-seq; circles, n = 24) and GSE180722 (microarray; squares, n = 13). Each point represents one donor. Pearson and Spearman correlation coefficients and corresponding two-sided, unadjusted $P$ values are shown. Solid lines represent linear regression fits, and shaded areas indicate their 95% confidence intervals. AUD, alcohol use disorder; CON, controls.

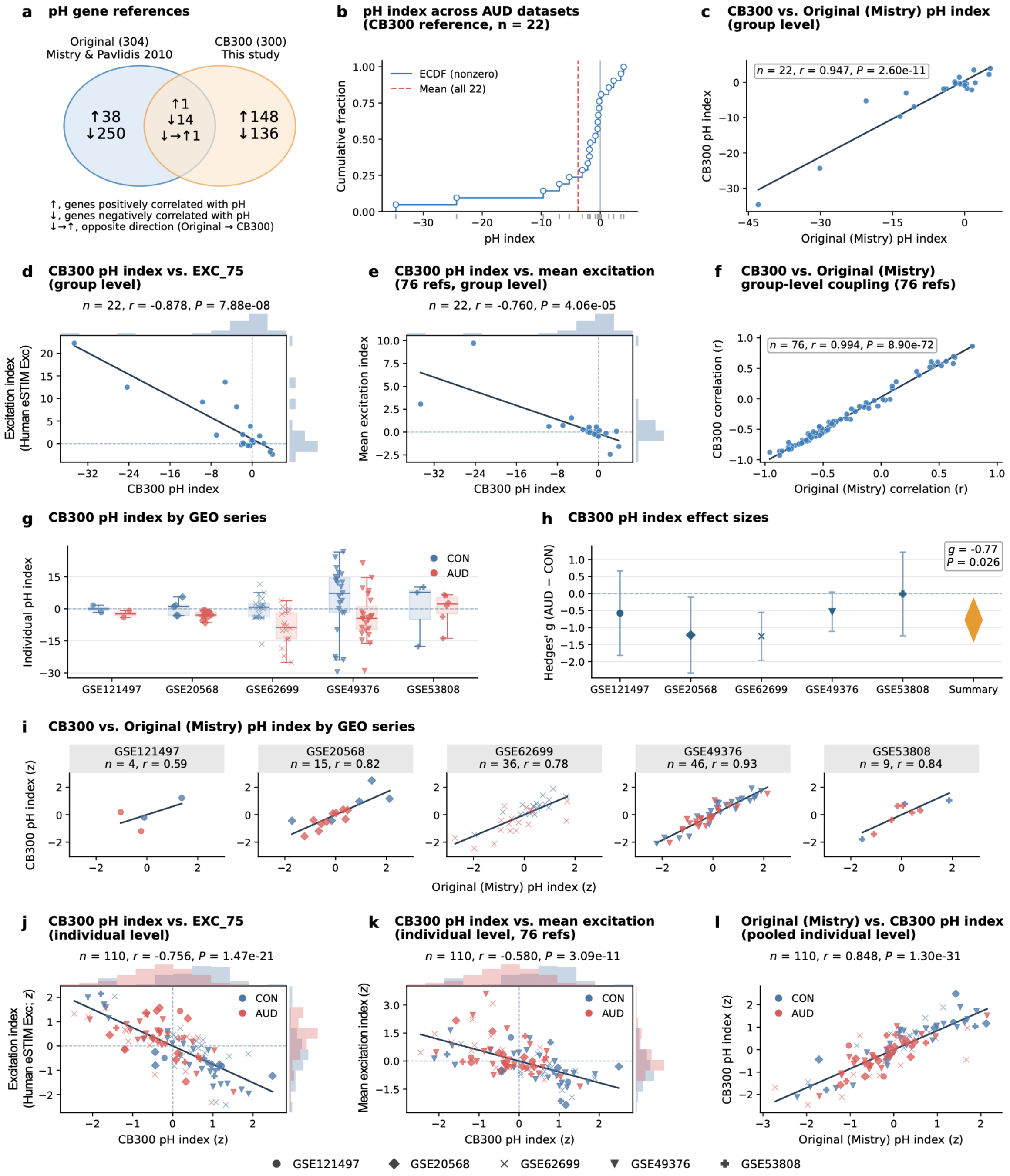


**Supplementary Figure 9. Reproducibility of group- and individual-level transcriptomic findings using a newly established cerebellar pH reference. a,** Overlap between the original pH-associated gene reference (Mistry and Pavlidis, 2010; 304 genes) and the newly established cerebellar pH reference

(CB300; 150 positively and 150 negatively pH-associated genes). Upward and downward arrows indicate positive and negative correlations with brain pH, respectively. Of the 16 shared genes, 15 showed concordant directions of association with pH. **b–f,** Group-level analyses corresponding to Fig. 5. **b,** Empirical cumulative distribution of non-zero pH indices calculated using CB300 across AUD datasets. The red dashed line indicates the mean pH index across all 22 datasets, including the dataset with a zero index (two-sided Wilcoxon signed-rank test, $P = 0.0298$). **c,** Correlation between pH indices calculated using the original and CB300 references ($n = 22$, $r = 0.947$, $P = 2.60 \times 10^{-11}$). **d, e,** Correlations between CB300-based pH indices and excitation indices calculated using a representative excitation reference (EXC_75; d, $r = -0.878$, $P = 7.88 \times 10^{-8}$) or averaged across 76 excitation references (e, $r = -0.760$, $P = 4.06 \times 10^{-5}$). Each point in c–e represents an AUD–CON transcriptomic comparison ($n = 22$). **f,** Concordance of the correlations between pH and excitation indices obtained using the original and CB300 pH references. Each point represents one of the 76 excitation references ($r = 0.994$, $P = 8.90 \times 10^{-72}$). **g–l,** Individual-level analyses corresponding to Fig. 6. **g,** Distribution of CB300-based pH indices in AUD and CON individuals across five GEO series. Boxes indicate the median and interquartile range, with whiskers extending to the most extreme values within 1.5 times the interquartile range. **h,** Effect sizes of AUD-associated differences in CB300-based pH indices. Circles and error bars indicate Hedges' $g$ and 95% confidence intervals (CIs), respectively. The orange diamond represents the summary effect size and its 95% CI estimated using a random-effects meta-analysis ($g = -0.772$, 95% CI [$-1.392$, $-0.153$], $P = 0.0257$). **i,** Within-series correlations between pH indices calculated using the original and CB300 references. **j, k,** Correlations between CB300-based pH indices and excitation indices calculated using EXC_75 (j, $r = -0.756$, $P = 1.47 \times 10^{-21}$) or averaged across 76 excitation references (k, $r = -0.580$, $P = 3.09 \times 10^{-11}$). **l,** Correlation between pH indices calculated using the original and CB300 references across all 110 individuals ($r = 0.848$, $P = 1.30 \times 10^{-31}$). Datasets used to construct CB300 were excluded from the group- and individual-level analyses to avoid circularity, leaving 22 transcriptomic comparisons and 110 individuals (59 AUD and 51 CON), respectively. Indices in i–l were standardized within each GEO series. Blue and red symbols in g, j–l represent CON and AUD individuals, respectively, with different symbol shapes indicating different GEO series. Marginal histograms in d, e, j, k show the distributions of the corresponding indices. Solid lines in scatter plots indicate linear regression fits. Correlation coefficients ($r$) and corresponding two-sided $P$ values were calculated using Pearson's correlation test. The $P$ value in f is descriptive because the excitation references are not necessarily independent. AUD, alcohol use disorder; CON, control; GEO, Gene Expression Omnibus.

### Supplementary Methods

#### 1. Postmortem brain pH data curation and consolidation

Individual-level brain pH measurements and available metadata, including diagnosis, age at death, sex, postmortem interval (PMI), liver cirrhosis, blood alcohol concentration (BAC), and tissue source, were extracted from the original publications and publicly available datasets. Records without numerical pH values were excluded from quantitative analyses. The dataset reported by Qin et al.[26] was excluded because all 20 individuals matched those reported by Vetreno et al. (2021)[25] with respect to diagnosis, age, PMI, and brain pH. The resulting dataset comprised 961 brain pH measurements (469 AUD and 492 controls) across 26 study-level comparisons.

Because individuals from the same tissue source could have been included in multiple studies, we additionally constructed a consolidated dataset for each of the five tissue sources: the New South Wales Brain Tissue Resource Centre, the New York State Psychiatric Institute, the Cuyahoga County Coroner's Office, the Department of Forensic Medicine in Stockholm, and the coroner's office in Pittsburgh. Potentially duplicated donor records were evaluated by comparing available demographic and postmortem metadata, including diagnosis, age, sex, PMI, and brain pH. Records identified as originating from the same donor were consolidated to minimize repeated representation of individual donors. Records for which donor identity could not be established with sufficient confidence were retained as separate observations.

The consolidated dataset comprised 591 individuals (294 AUD and 297 controls). This dataset was used for tissue-source-level meta-analysis and pooled individual-level analyses of demographic and alcohol-related factors. Individuals with missing values for a variable were excluded from the corresponding analysis.

#### 2. Statistical analysis of measured brain pH

*Meta-analysis of brain pH differences*

For each study-level comparison, brain pH values are summarized as means and standard errors of the mean (SEM), and differences between AUD and control groups were evaluated using two-sided Student's $t$-tests. Standardized mean differences were calculated as Hedges' $g$:

$$g = J \times \frac{M_{\mathrm{AUD}} - M_{\mathrm{CON}}}{\mathrm{SD}_{\mathrm{pooled}}},$$

where $M_{\mathrm{AUD}}$ and $M_{\mathrm{CON}}$ represent the mean pH values of the AUD and control groups, respectively, and $\mathrm{SD}_{\mathrm{pooled}}$ denotes the pooled within-group standard deviation. The small-sample correction factor, $J$, was calculated as:

$$J = 1 - \frac{3}{4df - 1}.$$

The sampling variance of Hedges' $g$ was estimated as:

$$\mathrm{Var}(g) = \frac{n_{\mathrm{AUD}} + n_{\mathrm{CON}}}{n_{\mathrm{AUD}} n_{\mathrm{CON}}} + \frac{g^2}{2df},$$

$$df = n_{\mathrm{AUD}} + n_{\mathrm{CON}} - 2.$$

Random-effects meta-analyses were performed using inverse-variance weighting, with between-study variance ($\tau^2$) estimated by restricted maximum likelihood (REML). For the 26 study-level comparisons, confidence intervals and $P$-values for the pooled effect were calculated using normal approximation (Wald inference). For the sensitivity analysis across five independent tissue sources, modified Hartung–Knapp inference was used to account for the small number of comparisons. Between-study heterogeneity was assessed using Cochran's $Q$ and $I^2$. Potential small-study effects were assessed by visual inspection of funnel plots and Egger's regression test.

##### *Analysis of demographic and alcohol-related factors*

For pooled individual-level analyses, brain pH values were standardized within each tissue source using $z$-score normalization:

$$z_i = \frac{\mathrm{pH}_i - \overline{\mathrm{pH}}}{\mathrm{SD}(\mathrm{pH})},$$

where the mean and standard deviation were calculated across AUD and control individuals within the corresponding tissue source.

The effects of sex, diagnosis, and their interaction on standardized brain pH were evaluated using two-way ANOVA with Type II sums of squares (Fig. 3a). The associations of age and PMI with standardized brain pH were examined using Pearson correlation analysis. To assess the effect of AUD diagnosis after adjustment for age and PMI, ANCOVA was performed on study-level data, with study, diagnosis, their interaction, age, and PMI included in the model. Only records with available data for both age and PMI were included, and study levels without eligible observations were excluded before model fitting. Sum-to-zero contrasts and Type III sums of squares were used to evaluate the effects.

The potential contribution of liver cirrhosis was examined using multiple linear regression, with standardized brain pH as the dependent variable and AUD diagnosis and cirrhosis status as binary explanatory variables (Fig. 3c), according to the following model:

$$z_{\mathrm{pH}} = \beta_0 + \beta_1 D_{\mathrm{AUD}} + \beta_2 D_{\mathrm{cirrhosis}} + \varepsilon \ ,$$

where DAUD and Dcirrhosis were coded as (0, 0) for controls, (1, 0) for AUD individuals without cirrhosis, and (1, 1) for AUD individuals with cirrhosis. The coefficients $\beta_1$ and $\beta_2$ represent the effect of AUD in the absence of cirrhosis and the additional effect of cirrhosis among AUD individuals, respectively.

##### *Association between brain pH and blood alcohol concentration*

Pearson correlation coefficients between brain pH and BAC were calculated separately for each study using the donor-consolidated dataset, with individuals grouped according to their retained study labels. For pooled analyses, BAC values were converted to g/100 mL using the reported units when available; otherwise, the most plausible units were inferred from the reported concentration ranges. Correlation coefficients were transformed to Fisher $z$ values:

$$z = \operatorname{atanh}(r) \ ,$$

with corresponding standard errors calculated as:

$$\mathrm{SE}(z) = \frac{1}{\sqrt{n-3}} \ .$$

Two studies were excluded from the correlation meta-analysis because the correlation coefficient could not be reliably estimated owing to insufficient sample size or lack of variation in BAC. The resulting Fisher $z$ values from 10 studies were combined using random-effects meta-analysis with REML estimation and Wald inference (Fig. 3d). The pooled estimate and its confidence interval were back-transformed to the correlation scale using the hyperbolic tangent function.

A corresponding meta-analysis was performed across the five independent tissue sources (Supplementary Fig. 4). In addition, Pearson correlation analysis was performed using pooled BAC values and tissue-source-standardized brain pH values from 296 individuals (Fig. 3e).

##### *ROC analysis of measured brain pH*

The discriminatory performance of brain pH was evaluated using the consolidated dataset of 591 individuals (294 AUD and 297 controls). Logistic regression with tissue-source-standardized brain pH as the predictor was performed using leave-one-out cross-validation. Logistic regression models were fitted using scikit-learn with the LBFGS solver, L2 regularization ($C = 1.0$), and a maximum of 1,000 iterations. Predicted probabilities obtained for the held-out individuals were used to construct the receiver operating characteristic (ROC) curve and calculate the area under the curve (AUC). The distributions of held-out predicted probabilities were additionally compared between AUD and control groups using a two-sided Mann–Whitney $U$ test (Supplementary Fig. 3).

#### 3. Preparation of transcriptional reference signatures

##### *pH-associated transcriptional reference*

The pH-associated transcriptional reference was derived from a previously published meta-analysis of human postmortem cortical gene expression datasets[27]. Genes with a meta-analysis $Q$-value $< 0.001$ were selected, comprising 39 genes positively associated with brain pH and 268 genes negatively associated with brain pH. These genes were combined into a directional reference signature, retaining the sign of their association with pH. Positive and negative associations were treated as upregulated and downregulated components, respectively, for subsequent Running Fisher comparisons[28]. Gene identifiers were standardized, and duplicate gene entries were consolidated before analysis, yielding 304 unique gene symbols (39 positively and 265 negatively associated with brain pH).

##### *AUD and neural excitation-related transcriptional profiles*

AUD-associated and neural excitation-related transcriptional profiles were obtained primarily from

BaseSpace Correlation Engine, as described in the main Methods. Additional reference profiles were manually imported from mouse dentate gyrus optogenetic stimulation experiments (GSE227200)[29] and a human hippocampal epilepsy dataset (GSE256068). In the optogenetic stimulation study, dentate gyrus tissues were collected 24 hours or 2 weeks after three or ten stimulation sessions.

For each transcriptomic comparison, genes with fold changes >1.2 or <1/1.2 and unadjusted $P < 0.05$ were selected. Gene identifiers were matched without regard to letter case. When multiple entries corresponded to the same gene identifier, the entry with the largest absolute fold change was retained. Upregulated and downregulated genes were ranked separately by the magnitude of expression changes, retaining up to 500 genes per direction. For cross-species comparisons, gene identifiers provided in the source transcriptional profiles were used directly. No additional ortholog mapping was performed during the RFind-based analyses, and non-symbol identifiers, such as probe identifiers and accession numbers, were not specifically excluded.

##### *Human acute electrical stimulation references (GSE224952)*

Two additional neural excitation-related references were generated from GSE224952, representing transcriptional responses of human cortical excitatory (Exc) and inhibitory (Inh) neurons approximately 30 minutes after acute electrical stimulation. Separate pseudobulk expression profiles were analyzed for the two neuronal populations using processed expression data from four paired donors. Expression changes were evaluated within donors, and exploratory paired statistical tests were used to obtain gene-level *P*-values. Genes were selected using fold-change thresholds (>1.2 or <1/1.2) and unadjusted $P < 0.05$, and ranked separately by the absolute magnitude of their expression changes, retaining up to 500 genes per direction for group-level analyses. For individual-level analyses, all genes meeting the selection criteria were retained in the reference files, allowing intersection with the measured gene universe before selecting up to 500 genes per direction. These analyses used processed expression values rather than raw-count-based differential expression modeling.

The complete collection of AUD and neural excitation-related profiles is provided in Supplementary Table 3.

#### 4. Pathway- and gene-level meta-analysis of AUD- and pH-associated transcriptional signatures

Pathway- and gene-level meta-analyses were performed using BaseSpace Correlation Engine, integrating 27 input transcriptional profiles comprising 26 AUD–control comparisons and the directional pH-associated gene signature.

For pathway-level analysis, each input profile was compared with Gene Ontology (GO) terms and canonical pathways from MSigDB using the Running Fisher-based enrichment framework. Enrichment results were integrated across the input profiles to identify biological categories recurrently associated with AUD and pH-related transcriptional changes. Both biological process and cellular component categories were considered. Representative enriched categories are presented in Fig. 4b.

For gene-level analysis, we examined genes recurrently represented across the same 27 input profiles. BaseSpace-derived gene-level results included an overall gene score and specificity, defined as the number of input profiles in which a gene was represented. Because specificity does not indicate the direction of expression changes, the direction of association with pH and the frequency and direction of changes across AUD datasets were also examined. Representative genes are presented in Fig. 4c and Table 1, and the complete gene-level results are provided in Supplementary Table 5.

#### 5. Implementation of the RFind-based Running Fisher algorithm

Signed transcriptomic similarity indices were calculated using a Python implementation of the ranked Running Fisher algorithm based on RFind-sc developed by Murano and Miyakawa[30]. This implementation reproduced the core ranked-list comparison and four-component scoring procedure rather than directly executing the original R package.

For two ranked gene lists, the Running Fisher algorithm evaluates the statistical significance of gene overlap across combinations of rank cutoffs. At each pair of cutoffs, the upper-tail hypergeometric probability was calculated from the number of overlapping genes, the sizes of the two ranked subsets, and the background gene universe. The minimum overlap probability across the evaluated cutoffs was retained, and the corresponding Running Fisher score was defined as $-\log_{10}$ of this probability. For computational efficiency, cutoffs were evaluated at the ranks of genes shared between the two lists, which are sufficient to identify the minimum overlap probability from the full ranked-list scan. Hypergeometric probabilities were evaluated on the logarithmic scale to improve numerical stability.

Each transcriptomic comparison and reference signature was divided into upregulated and downregulated gene lists. Four directional Running Fisher scores were calculated: up–up, up–down, down–up, and down–down. These scores were combined into a signed similarity index:

$$S = \text{RF}_{(\text{up,up})} - \text{RF}_{(\text{up,down})} - \text{RF}_{(\text{down,up})} + \text{RF}_{(\text{down,down})} \ ,$$

where RF denotes the non-negative Running Fisher score for each directional comparison. Positive indices indicate concordant transcriptional changes, whereas negative indices indicate opposing changes. A score of zero was assigned to directional comparisons without overlapping genes. Individual Running Fisher components were capped at 300, and the final signed indices were restricted to the range −300 to +300.

For group-level analyses, a nominal background universe of 20,000 genes was used because the complete sets of genes tested in the original transcriptomic datasets were unavailable. To assess the influence of this assumption, sensitivity analyses were performed using background universe sizes of 10,000, 15,000, 20,000, and 25,000 genes. For individual-level analyses, the number of valid measured genes in each expression dataset was used as the background universe.

#### 6. Group-level transcriptomic analyses and robustness assessments

For group-level analyses (Fig. 5), each of the 26 AUD transcriptomic comparisons was evaluated against the directional pH-associated reference and each of the 76 neural excitation-related references using the RFind-based scoring procedure described above. The resulting signed similarity scores were used as pH and neural excitation indices, respectively.

Initial exploratory analyses were performed using BaseSpace Correlation Engine. In these analyses, the reported overlap *P*-value was converted into a signed similarity index according to the direction of transcriptomic similarity:

$$\text{Index} = \text{sign}(\text{similarity}) \times \left[-\log_{10}\left(P_{\text{overlap}}\right)\right] \ ,$$

Unlike the BaseSpace-derived index, the RFind-based index combines four directional Running Fisher scores. Therefore, absolute index magnitudes obtained using the two implementations are not directly comparable. The approaches were compared primarily in terms of the direction and overall consistency of their results. Corresponding indices and correlation coefficients are provided in Supplementary Tables 6–8.

The distribution of pH indices across the 26 AUD comparisons was evaluated against zero using a two-sided Wilcoxon signed-rank test. For each neural excitation reference, Pearson correlation coefficients were calculated between the pH and neural excitation indices across the 26 AUD comparisons. The distribution of the resulting 76 correlation coefficients was evaluated against zero using a two-sided Wilcoxon signed-rank test. Reference-specific correlation *P*-values were adjusted for multiple testing using the Benjamini–Hochberg procedure.

Because the neural excitation references were not necessarily independent, an additional permutation analysis was performed to assess the overall negative association while preserving the dependence structure among references. The 26 pH indices were jointly permuted relative to the entire excitation-index matrix. For each of 10,000 permutations, correlations were recalculated for all 76 references, and the median correlation coefficient was compared with the observed median. Leave-one-out analyses were also performed by sequentially excluding each AUD comparison and recalculating the correlation distributions. Together with the background-universe sensitivity analyses described above, these procedures were used to assess the robustness of the group-level findings.

#### 7. Processing of individual-level transcriptomic data and calculation of individual indices

For the individual-level analyses presented in Fig. 6, publicly available gene expression data were obtained from seven GEO Series (GSE182440, GSE181813, GSE121497, GSE62699, GSE53808, GSE20568, and GSE49376), corresponding to the 26 AUD–control transcriptomic comparisons included in the group-level analyses. Data were processed according to their respective expression platforms. RNA-sequencing counts were converted to $\log_2$ counts per million plus one [$\log_2(\text{CPM} + 1)$], whereas processed microarray expression values were used on a $\log_2$ scale, with transformation applied when necessary. Gene identifiers were mapped to gene symbols, and samples were assigned to their corresponding diagnostic groups and brain regions.

For each individual and gene, expression was compared with the arithmetic mean of the corresponding control-group expression values on a linear scale. Individual $\log_2$ fold changes were calculated by subtracting the $\log_2$-transformed control-group mean from the individual's $\log_2$ expression level. For control individuals, a leave-one-out procedure was applied to exclude the individual being evaluated from the control-group mean. Multiple technical measurements from the same individual and brain region were combined before calculating individual expression changes.

Genes with fold changes $>1.2$ or $<1/1.2$ were classified as upregulated or downregulated, respectively.

Genes were ranked separately by the magnitude of their fold changes, retaining up to 500 genes per direction. No gene-level statistical significance threshold was applied because expression changes were calculated for individual subjects without biological replication. For GSE20568, only 1,224 genes could be unambiguously mapped; therefore, up to 100 genes per direction were retained. The number of valid measured genes in each expression dataset was used as the background universe for individual-level Running Fisher analyses.

Individual directional gene lists were compared with the pH-associated reference and each of the 76 neural excitation-related references using the RFind-based scoring procedure described above. The resulting signed similarity scores were used directly as individual pH and neural excitation indices. For each individual, the mean neural excitation index was calculated as the arithmetic mean of all evaluable excitation reference scores. In GSE20568, five references could not be evaluated and were treated as missing values rather than zeros; therefore, the mean excitation index was calculated from the remaining 71 references.

For the analysis of measured brain pH and individual pH and neural excitation indices (Supplementary Fig. 8), cerebellar microarray data from GSE180722 were additionally processed using the GPL23126 annotation available from Gemma[31]. Transcript clusters unambiguously mapped to individual genes were retained, and multiple transcript clusters corresponding to the same gene were collapsed using their median $\log_2$ expression values. Individual pH and neural excitation indices were calculated after excluding potentially overlapping donors, using the same scoring procedure described above. For GSE181813, indices derived exclusively from cerebellar transcriptomic profiles were used.

#### 8. Consolidation of repeated donors and individual-level statistical analyses

The 26 AUD–control transcriptomic comparisons yielded 302 individual-by-comparison observations. Because some individuals contributed to multiple comparisons or brain regions, repeated observations were consolidated to obtain one donor-level observation per GEO Series. For GSE49376, the overall alcohol dependence and alcohol abuse comparisons were retained, whereas additional sex-stratified comparisons involving the same individuals were excluded to avoid duplication. After consolidation within GEO Series, the dataset comprised 158 series-level donor observations. GSE181813 and GSE182440 included 24 overlapping individuals, yielding six independent donor sources and 134 unique individuals (71 AUD and 63 controls).

Differences in individual pH and mean neural excitation indices between AUD and control groups were quantified using Hedges' $g$, calculated separately for each GEO Series. For these analyses, the small-sample correction factor was calculated using the exact gamma-function expression:

$$J = \frac{\Gamma(\frac{df}{2})}{\sqrt{\frac{df}{2}}\,\Gamma(\frac{df-1}{2})},$$

where $df = n_{\mathrm{AUD}} + n_{\mathrm{CON}} - 2$. The sampling variance of Hedges' $g$ was estimated as:

$$\mathrm{Var}(g) = J^2 \times \frac{n_{\mathrm{AUD}} + n_{\mathrm{CON}}}{n_{\mathrm{AUD}} n_{\mathrm{CON}}} + \frac{g^2}{2df}.$$

Pooled effect sizes were estimated using random-effects meta-analysis with restricted maximum likelihood (REML) estimation. Confidence intervals and statistical significance were determined using modified Hartung–Knapp inference. In addition to the seven-series analyses, sensitivity analyses were performed using six independent donor sources after consolidating overlapping individuals.

For pooled correlation analyses, the raw pH indices and reference-specific neural excitation indices from GSE181813 and GSE182440 were averaged across the two series for each of the 24 shared donors, ensuring that each individual contributed only once to the pooled analyses. Individual pH and neural excitation indices were then standardized within each of the six independent donor sources using the mean and standard deviation calculated across AUD and control individuals. For the mean neural excitation index, raw signed scores were averaged across all evaluable excitation references before standardization. Thus, the standardized mean excitation index was not calculated as the average of separately standardized reference scores.

Pearson correlations were calculated between individual pH indices and either the excitation index derived from the representative reference EXC_75 (GSE224952; transcriptional response of human cortical excitatory neurons to acute electrical stimulation, Human eSTIM Exc) or the mean excitation index across evaluable references. Correlations were examined across all individuals and separately within AUD and control groups. To assess the associations after accounting for donor source and diagnosis, both indices were separately regressed on donor source and diagnosis as additive covariates, and Pearson correlations were calculated between the resulting residuals. Statistical significance was evaluated using 20,000 permutations of excitation-index residuals within donor source–diagnosis strata. Two-sided empirical $P$-values were calculated using a one-count correction.

Additional reference-specific correlation analyses were performed, with Benjamini–Hochberg correction for multiple testing where appropriate. Because the 76 excitation reference signatures were not necessarily independent, reference-specific results were interpreted as descriptive rather than independent replication. The pH and neural excitation indices represent transcriptional similarity to external reference signatures and do not constitute direct physiological measurements of brain pH or neuronal activity.

Pearson correlation coefficients were compared between diagnostic groups using Fisher's $z$-transformation (two-sided test).

For the analysis of measured brain pH and transcriptomic indices (Supplementary Fig. 8), individual indices were standardized within each GEO series, whereas measured brain pH values were retained on their original scale. Pearson and Spearman correlations were calculated across the pooled sample of 37 donors. As sensitivity analyses, partial Pearson correlations were calculated using three sets of covariates: (i) GEO series; (ii) GEO series and diagnosis; and (iii) GEO series, diagnosis, sex, and PMI. Partial correlations were calculated as Pearson correlations between residuals obtained after regressing each variable on the corresponding covariates. All $P$ values were two-sided and unadjusted for multiple comparisons (Supplementary Table 13).

#### 9. Sensitivity analyses for overlapping reference genes

To assess whether genes shared between the pH-associated and neural excitation-related reference signatures contributed to the observed associations, sensitivity analyses were performed at both the group and individual levels. For each of the 76 neural excitation references, genes also present in the pH-associated reference were removed before selecting up to 500 ranked upregulated and 500 ranked downregulated genes. Gene identifiers were matched without regard to letter case. The pH-associated reference, AUD expression profiles, background gene universes, and RFind-based scoring parameters were otherwise unchanged. Neural excitation indices were then recalculated using the resulting reference signatures.

For group-level analyses, Pearson correlations between pH and neural excitation indices were recalculated across the 26 AUD transcriptomic comparisons for each excitation reference. The distributions of reference-specific correlations before and after shared-gene removal were compared, including the number of negative correlations and their median values. The concordance between original and recalculated correlations was assessed using Pearson correlation analysis. In addition, the number of genes shared with the pH reference among the original ranked excitation genes was examined in relation to the original pH–excitation correlation coefficients using Pearson and Spearman correlation analyses (Supplementary Fig. 5).

For individual-level analyses, the original donor-specific gene lists were retained, including the 100-gene-per-direction limit for GSE20568. Neural excitation indices were recalculated using the modified references, and the mean excitation index was obtained from all evaluable reference scores. The resulting indices were analyzed using the same donor consolidation and standardization procedures as in the original analyses. Reference-specific correlations and correlations between individual pH indices and mean excitation indices were recalculated across 134 unique donors (Supplementary Fig. 6). Associations adjusted for donor source and diagnosis were reassessed using additive covariate adjustment and 20,000 stratified permutations. AUD–control differences in mean excitation indices were also reevaluated by random-effects meta-analysis across six independent donor sources, using REML estimation and modified Hartung–Knapp inference.

The robustness of diagnostic discrimination was additionally assessed by repeating ROC analyses using the recalculated mean excitation indices, as described below.

#### 10. ROC analysis of individual transcriptional indices

The discriminatory performance of individual transcriptional indices for AUD was evaluated using receiver operating characteristic (ROC) analysis. Three logistic regression models were constructed using (1) the pH index alone, (2) the mean neural excitation index across evaluable references alone, or (3) both indices as predictors. AUD diagnosis was treated as the positive outcome. Logistic regression models were fitted using scikit-learn with the LIBLINEAR solver and L2 regularization ($C = 1.0$).

Analyses included 134 unique individuals (71 AUD and 63 controls) from six independent donor sources, with overlapping donors consolidated as described above. The underlying individual transcriptional indices were calculated relative to the corresponding control-group expression profiles, as described in Section 7. The indices were standardized within each donor source using the available individual scores, without using diagnostic labels. Model performance was assessed using leave-one-cohort-out cross-validation, in which each independent donor source was held out in turn, and logistic regression models were fitted using the remaining sources. Index calculation and within-source standardization were performed before cross-validation, using data from each donor source, including the held-out source. Predicted probabilities for the held-out individuals were pooled across the six folds to construct ROC curves and calculate areas under the curve (AUCs) (Supplementary Fig. 7).

Uncertainty in AUC estimates was evaluated using 1,000 bootstrap replicates, with individuals resampled within donor source–diagnosis strata. The leave-one-cohort-out modeling procedure was repeated for each bootstrap sample, and 95% confidence intervals were calculated using the 2.5th and 97.5th percentiles of the bootstrap distributions. Differences in AUC between models were also evaluated using bootstrap confidence intervals.

To evaluate the influence of overlapping reference genes on diagnostic discrimination, the analyses were repeated using mean neural excitation indices recalculated after removing genes shared with the pH-associated reference. The original pH indices were retained, and the same cross-validation procedure was applied to the excitation-only and combined models.

#### 11. Construction of an alternative cerebellar pH-associated gene reference (CB300)

To assess the robustness of our transcriptome-based findings to the choice of pH-associated gene reference, we constructed an alternative reference using two publicly available transcriptomic datasets of the human postmortem cerebellum with measured brain pH values (GSE181813, RNA sequencing; GSE180722, microarray[8]). Three individuals in GSE180722 with potential donor overlap with GSE181813 were excluded, leaving 24 individuals (12 AUD and 12 controls) in the RNA-sequencing dataset and 13 individuals (7 AUD and 6 controls) in the microarray dataset.

For the RNA-sequencing dataset, genes with expression levels exceeding 1 count per million (CPM) in at least 25% of the samples were retained. For the microarray dataset, probes with unambiguous gene annotations were retained, and expression values from multiple probes mapping to the same gene were summarized using their median. Gene symbols were harmonized across the two datasets, and genes with non-finite or invariant expression values were excluded.

Within each dataset, gene-wise partial Pearson correlations between $\log_2$-transformed expression levels and measured brain pH were calculated, adjusting for diagnostic group, postmortem interval (PMI), batch and sex, where applicable. Sex was included as a covariate only in the RNA-sequencing dataset because all individuals in the microarray dataset were male. Age was not included because individual-level age information was unavailable in the GEO sample metadata. RNA integrity number (RIN) was not included in the primary analysis, given its potential association with biological processes underlying brain pH variation.

For the 10,386 genes evaluated in both datasets, partial correlation coefficients were combined using a fixed-effect meta-analysis after Fisher's $z$ transformation. Each dataset was weighted by the inverse of the approximate sampling variance of the Fisher-transformed partial correlation coefficient:

$$w_i = n_i - k_i - 3 \ ,$$

where $n_i$ is the sample size and $k_i$ is the number of covariates in dataset $i$. The pooled Fisher-transformed correlation coefficient was calculated as

$$z_{\text{meta}} = \frac{\sum_i w_i \ \text{arctanh}(r_i)}{\sum_i w_i} \ ,$$

where $r_i$ is the partial correlation coefficient in dataset $i$. The pooled estimate was then back-transformed to the correlation scale:

$$r_{\text{meta}} = \tanh(z_{meta}) \ ,$$

The standard error of the pooled Fisher-transformed estimate was calculated as

$$\text{SE}(z_{\text{meta}}) = \frac{1}{\sqrt{\sum_i w_i}} \ .$$

Two-sided gene-level P values were calculated using the standard normal distribution based on the ratio of $z_{\text{meta}}$ to its standard error and adjusted for multiple testing using the Benjamini–Hochberg false discovery rate (FDR) procedure.

Genes showing concordant directions of association with brain pH across the two datasets were ranked separately according to the strength of their positive and negative meta-analytic correlations. The 150 most positively associated and 150 most negatively associated genes were selected to construct a direction-balanced reference of 300 genes (CB300), comparable in size to the original pH reference. No additional significance threshold was imposed for this rank-based selection.

For the sensitivity analyses of the group- and individual-level findings, CB300 was substituted for the original pH-associated gene reference, with the remaining index calculation procedures unchanged. To minimize circularity, the datasets used to construct CB300 and a dataset sharing donors with one of the discovery datasets (GSE181813, GSE180722 and GSE182440) were excluded from these analyses. This resulted in 22 group-level transcriptomic comparisons and 110 individuals (59 AUD and 51 controls) from five GEO series for the individual-level analyses.

#### Supplementary References


1. Alexander-Kaufman, K., James, G., Sheedy, D., Harper, C. & Matsumoto, I. Differential protein expression in the prefrontal white matter of human alcoholics: a proteomics study. *Mol. Psychiatry* **11**, 56–65 (2006).
2. Bach, H. *et al.* Alcoholics have more tryptophan hydroxylase 2 mRNA and protein in the dorsal and median raphe nuclei. *Alcohol. Clin. Exp. Res.* **38**, 1894–1901 (2014).
3. Bazov, I. *et al.* The endogenous opioid system in human alcoholics: molecular adaptations in brain areas involved in cognitive control of addiction. *Addict. Biol.* **18**, 161–169 (2013).
4. Bazov, I. *et al.* Downregulation of the neuronal opioid gene expression concomitantly with neuronal decline in dorsolateral prefrontal cortex of human alcoholics. *Transl. Psychiatry* **8**, 122 (2018).
5. Bazov, I. *et al.* Dynorphin and κ-Opioid Receptor Dysregulation in the Dopaminergic Reward System of Human Alcoholics. *Mol. Neurobiol.* **55**, 7049 (2018).
6. Coleman, L. G., Zou, J., Qin, L. & Crews, F. T. HMGB1/IL-1β complexes regulate neuroimmune responses in alcoholism. *Brain. Behav. Immun.* **72**, 61–77 (2018).
7. McClintick, J. N. *et al.* Stress-response pathways are altered in the hippocampus of chronic alcoholics. *Alcohol Fayettev. N* **47**, 505–515 (2013).
8. Lim, Y. *et al.* Exploration of alcohol use disorder-associated brain miRNA-mRNA regulatory networks. *Transl. Psychiatry* **11**, 504 (2021).
9. Hansson, A. C. *et al.* Oxytocin Reduces Alcohol Cue-Reactivity in Alcohol-Dependent Rats and

Humans. *Neuropsychopharmacol. Off. Publ. Am. Coll. Neuropsychopharmacol.* **43**, 1235–1246 (2018).

10. Hermann, D. *et al.* Low μ-Opioid Receptor Status in Alcohol Dependence Identified by Combined Positron Emission Tomography and Post-Mortem Brain Analysis. *Neuropsychopharmacol. Off. Publ. Am. Coll. Neuropsychopharmacol.* **42**, 606–614 (2017).
11. Hirth, N. *et al.* Convergent evidence from alcohol-dependent humans and rats for a hyperdopaminergic state in protracted abstinence. *Proc. Natl. Acad. Sci. U. S. A.* **113**, 3024–3029 (2016).
12. Jin, Z. *et al.* Expression of specific ionotropic glutamate and GABA-A receptor subunits is decreased in central amygdala of alcoholics. *Front. Cell. Neurosci.* **8**, 288 (2014).
13. Jin, Z. *et al.* Selective increases of AMPA, NMDA, and kainate receptor subunit mRNAs in the hippocampus and orbitofrontal cortex but not in prefrontal cortex of human alcoholics. *Front. Cell. Neurosci.* **8**, 11 (2014).
14. Jope, R. S. *et al.* Selective increases in phosphoinositide signaling activity and G protein levels in postmortem brain from subjects with schizophrenia or alcohol dependence. *J. Neurochem.* **70**, 763–771 (1998).
15. Le Maître, T. W., Dhanabalan, G., Bogdanovic, N., Alkass, K. & Druid, H. Effects of Alcohol Abuse on Proliferating Cells, Stem/Progenitor Cells, and Immature Neurons in the Adult Human Hippocampus. *Neuropsychopharmacol. Off. Publ. Am. Coll. Neuropsychopharmacol.* **43**, 690–699 (2018).
16. Lee, M. R. *et al.* Effect of alcohol use disorder on oxytocin peptide and receptor mRNA expression in human brain: A post-mortem case-control study. *Psychoneuroendocrinology* **85**, 14–19 (2017).
17. Miguel-Hidalgo, J. J. *et al.* Glia pathology in the prefrontal cortex in alcohol dependence with and without depressive symptoms. *Biol. Psychiatry* **52**, 1121–1133 (2002).
18. Mulholland, P. J. *et al.* Adaptor protein complex 2 in the orbitofrontal cortex predicts alcohol use disorder. *Mol. Psychiatry* **28**, 4766–4776 (2023).
19. Okvist, A. *et al.* Neuroadaptations in human chronic alcoholics: dysregulation of the NF-kappaB system. *PloS One* **2**, e930 (2007).
20. Rasool, A. E., Furlong, T. & Prasad, A. A. Microglia activity in the human basal ganglia is altered in alcohol use disorder and reversed with remission from alcohol. *Addict. Biol.* **29**, e13374 (2024).
21. Rubio-Araiz, A. *et al.* Disruption of blood-brain barrier integrity in postmortem alcoholic brain: preclinical evidence of TLR4 involvement from a binge-like drinking model. *Addict. Biol.* **22**, 1103–1116 (2017).

22. Taqi, M. M. *et al.* Prodynorphin CpG-SNPs associated with alcohol dependence: elevated methylation in the brain of human alcoholics. *Addict. Biol.* **16**, 499–509 (2011).
23. Teng, P.-N. *et al.* Brain proteomic atlas of alcohol use disorder in adult males. *Transl. Psychiatry* **13**, 318 (2023).
24. Underwood, M. D., Mann, J. J., Huang, Y.-Y. & Arango, V. Family history of alcoholism is associated with lower 5-HT2A receptor binding in the prefrontal cortex. *Alcohol. Clin. Exp. Res.* **32**, 593–599 (2008).
25. Vetreno, R. P., Qin, L., Leon G Coleman, J. & Crews, F. T. Increased Toll-like Receptor-MyD88-NFκB-Proinflammatory neuroimmune signaling in the orbitofrontal cortex of humans with alcohol use disorder. *Alcohol. Clin. Exp. Res.* **45**, 1747 (2021).
26. Qin, L., Vetreno, R. P. & Crews, F. T. NADPH oxidase and endoplasmic reticulum stress is associated with neuronal degeneration in orbitofrontal cortex of individuals with alcohol use disorder. *Addict. Biol.* **28**, e13262 (2023).
27. Mistry, M. & Pavlidis, P. A cross-laboratory comparison of expression profiling data from normal human postmortem brain. *Neuroscience* **167**, 384–395 (2010).
28. Hagihara, H., Murano, T. & Miyakawa, T. The gene expression patterns as surrogate indices of pH in the brain. *Front. Psychiatry* **14**, 1151480 (2023).
29. Murano, T. *et al.* Repetitive neuronal activation regulates cellular maturation state via nuclear reprogramming. *Nat. Commun.* **17**, 5881 (2026).
30. Murano, T. & Miyakawa, T. RFind-sc maps single cells onto biological axes defined by external gene signatures. *bioRxiv* 10.21.759514 (2026) doi:10.64898/2026.10.21.759514.
31. Lim, N. *et al.* Curation of over 10 000 transcriptomic studies to enable data reuse. *Database* **2021**, baab006 (2021).
